# Interferon γ is neuropathogenic in the inflamed ocular surface

**DOI:** 10.64898/2026.12.26.776845

**Authors:** Maia Jazmín Martinez Gomez, Juliana Bernatowiez, Manuela Pizzano, Alexia Vereertbrugghen, Florencia Sabbione, Irene A Keitelman, Douglas Vera Aguilar, Federico Fuentes, Mirta N Giordano, Analía S Trevani, Jeremías G Galletti

**Affiliations:** Innate Immunity Laboratory, Institute of Experimental Medicine (CONICET/National Academy of Medicine of Buenos Aires), Buenos Aires, Argentina; Ocular Neuroimmunology Laboratory, Institute of Biology and Experimental Medicine (CONICET), Buenos Aires, Argentina; Confocal Microscopy Unit, Institute of Experimental Medicine (CONICET/National Academy of Medicine of Buenos Aires), Buenos Aires, Argentina

**Keywords:** corneal nerves, T cells, cornea, corneal neuropathy, neuroinflammation, interferon γ

## Abstract

**Purpose:** Corneal neuropathy underlies many symptoms of dry eye and other immune-driven ocular surface diseases. Th1 CD4+ T cells promote corneal nerve abnormalities, but the downstream effectors are unknown. We tested whether interferon (IFN)γ drives corneal nerve pathology.

**Methods:** Mice received subconjunctival IFNγ or interleukin (IL)-17 as a comparator. In a Th1-driven ocular inflammation model, we neutralized IFNγ locally or gave topical pravastatin, which inhibits IFNγ-induced CIITA activation. In a lacrimal gland excision dry eye model, we compared topical pravastatin with the RORγt inhibitor SR1001. We measured corneal mechanosensitivity, capsaicin sensitivity and intraepithelial nerve morphology. We also profiled the trigeminal ganglion by RNA-seq, tested cytokine effects on cultured trigeminal neurons, and reanalyzed public single-cell data from corneal afferents.

**Results:** IFNγ, but not IL-17, decreased mechanosensitivity, increased capsaicin sensitivity and reduced intraepithelial nerve density, mainly in the central cornea. In the Th1 model, IFNγ neutralization prevented these functional and structural changes. IFNγ shortened neurites of cultured trigeminal neurons. Over 80% of corneal afferents expressed both IFNγ receptor chains, while fewer than 10% co-expressed IL-17 receptor chains. Topical pravastatin preserved nerve function in the Th1 model but not nerve morphology. In dry eye, pravastatin improved mechanosensitivity while RORγt inhibition had a smaller effect, but neither prevented nerve loss.

**Conclusions:** IFNγ is neuropathogenic in the inflamed ocular surface and may act directly on corneal sensory neurons. It contributes to nerve dysfunction in dry eye but is unlikely to be its only driver. IFNγ signaling is a candidate target for immune-mediated corneal neuropathy.

## Introduction

The clear, smooth cornea is continuously challenged by wetting/drying cycles and environmental threats. Within the ocular surface, the abundant corneal nerves maintain homeostasis by sensing wetness and temperature, modulating local immunity, and providing trophic factors to the corneal epithelium^1,2^. Consistent with these roles, many ocular surface disorders present with corneal nerve dysfunction. In the case of dry eye disease, sensorineural abnormalities are a defining element of its pathophysiology and explain the most burdensome symptoms^3^. However, the mechanisms that lead to corneal nerve pathology, i.e., neuropathy, in dry eye and other disorders are not fully understood.

Dysregulated adaptive immunity is a major driver of ocular surface disease^4,5^. In dry eye disease, Th1 and Th17 CD4+ T cells sustain ocular surface inflammation^6–8^, in part by producing interferon (IFN)γ and interleukin (IL)-17, two effector cytokines with diverse downstream targets^9–11^. Multiple reports have confirmed that IFNγ and/or IL-17 exert pathogenic effects on corneal and conjunctival epithelial cells^10–14^, conjunctival goblet cells^15–17^, and macrophages^18–20^, among other cell types. However, whether any of these cytokines affect corneal nerves in ocular surface disease is unclear. Using mouse models of dry eye, herpetic keratitis, and ocular graft-versus-host disease, we and others reported that adaptive T cell-driven immunity, and especially Th1 CD4+ T cells, initiate corneal neuropathy^21–23^. Nonetheless, the corneal nerve-targeting effector mechanisms downstream of ocular T cell engagement in these models remain unknown, and in this context, Th1-associated IFNγ signaling seems a likely candidate.

Emerging evidence indicates that both IFNγ- and IL-17 signaling may affect sensory neurons and peripheral nerves. During development, IFNγ either promotes or inhibits neurite growth depending on its concentration and timing^24,25^, whereas IL-17 favors neurite growth in adult sympathetic neurons^26^. IL-17 also contributes to nerve regeneration in the injured cornea^27^. Dorsal root ganglion sensory neurons express IFNγ and IL-17 receptors, and both cytokines can also modulate their excitability^28–32^. These neurons release IFNγ upon axonal injury, which fosters regeneration by reparative innate immune activation^33^, while macrophage-released IL-17 increases nociceptive sensitivity, evoking pain^34^. Of note, IFNγ produced by CD4+ T cells contributes to corneal nerve degeneration in a diabetic keratopathy model^35^, though the activation stimuli and site of action of these cells in the setting of diabetes remain unknown. Most of these studies were performed in primary sensory neurons from the dorsal root ganglia, while ocular surface innervation is supplied by sensory neurons that sit in the V1 region of the trigeminal ganglion^36^. Although trigeminal and dorsal root ganglion sensory neurons are regarded as similar, they differ transcriptionally and functionally in their response to nociceptive sensitization^37–40^.

Based on all the above, we hypothesized that IFNγ is an effector of corneal neuropathy in immune-driven ocular surface disease. IFNγ and IL-17 signaling often coexist but have complementary or even contrasting non-neural effects in these disorders^10–20^. Therefore, we set out to dissect the contribution of IFNγ and IL-17 to corneal nerve pathology in different models of inflammatory ocular surface disease.

## Materials and methods

### Mice

C57BL/6 (C57BL/6NCrl) mice were originally obtained from Charles River Laboratories (Wilmington, MA, USA). Mice were bred and maintained at the Institute of Experimental Medicine’s conventional animal facility. All mice were 6-8 weeks old at the beginning of the experiments, and both male and female mice were included. All protocols were approved by the Institute of Experimental Medicine animal ethics committee (approval #084/2020) and adhered to the Association for Research in Vision and Ophthalmology Statement for the Use of Animals in Ophthalmic and Vision Research.

### Ocular cytokine delivery

Mice were anesthetized by i.p. injection of ketamine (80 mg/kg) and xylazine (8 mg/kg). Topical anesthesia (5 μL ophthalmic 0.5% proparacaine, Poen-caína, Laboratorio Poen, Argentina) was applied to both eyes before starting the procedure. Working under a dissection microscope, the lids were gently retracted using blunt forceps, and then a subconjunctival injection was performed in the superotemporal quadrant with a 30G needle attached to a Hamilton precision syringe. Five μL of either recombinant IFNγ (#575306, BioLegend, San Diego, CA, USA) or IL-17 (#576004, BioLegend) at 30 μg/ml concentration (or saline as a control) was injected. The eyes were protected from desiccation with sodium hyaluronate 0.4% (Dropstar LC, Laboratorio Poen, Argentina) until the animal recovered from anesthesia.

### Immunization, ocular challenge and IFNγ neutralization

For Th1 skewing, mice received 0.1 ml of a 1:1 PBS:complete Freund’s adjuvant (CFA) emulsion containing 100 µg OVA subcutaneously in the flank (day 0). From day 21, mice were instilled once daily with 5 µl/eye of 50 mg/ml OVA for 10 days^41^. For IFNγ neutralization, mice additionally received a subconjunctival injection of 5 µl of anti-IFNγ antibody (1 mg/ml; #505847, BioLegend, clone XMG1.2) or isotype control (#400457, BioLegend, clone RTK2071) in both eyes every 3 days during the challenge period, using the injection technique described above.

### Lacrimal gland excision surgery

Mice were anesthetized by i.p. injection of ketamine (80 mg/kg) and xylazine (8 mg/kg) and placed on a heated pad. Excision surgery comprised four steps^42^: first, a 3-mm-long incision was made along the middle third of the line joining the lateral canthus of the ear and the pinna; second, the superior pole of the extraorbital lacrimal gland was exposed by incising the ensheathing fibrous capsule that surrounds it; third, the lacrimal gland was pulled out gently and excised taking special care not to damage the blood vessels next to its inferior pole; fourth, the skin was closed using 6-0 nylon thread. The glands from both sides were excised sequentially. Sham surgery consisted of only steps 1 and 4. In all cases, a single dose of 10 mg/kg diclofenac sodium was injected s.c. in the scruff for postoperative analgesia, and ciprofloxacin ointment was applied over the wound once the surgery was completed. The eyes were protected from desiccation as described above.

### Assessment of corneal epithelial barrier function

Corneal fluorescein uptake of dextran-fluorescein isothiocyanate was used as an indicator of epithelial integrity^43^. In brief, 0.5 μL of dextran-fluorescein isothiocyanate [average molecular weight, 3000 to 5000; 10 mg/mL in phosphate-buffered saline (PBS)] was applied to each eye and then the mouse was returned to its cage. After 3 minutes, a 10-second-long video of each eye under blue light was captured with the aid of a fluorescence-adapted dissection microscope (NightSea SFA-RB; Electron Microscopy Sciences, Hatfield, PA). For analysis, a masked observer exported a representative video frame as an image and selected the corneal area suitable for analysis, excluding reflections and other artifacts, using ImageJ software. Then, the green channel was extracted, and the mean fluorescence intensity within the resulting region of interest was calculated after background subtraction (50-pixel rolling ball radius), and the average of both eyes was used for analysis.

### Assessment of corneal mechanical sensitivity

Mechanical thresholds were determined using a mouse-adapted version of Cochet-Bonnet esthesiometry^44^. Nylon 6-0 monofilament was cut into segments of varying lengths (1.0 to 5.5 cm in 0.5-cm steps). With the mouse held firmly in one hand, the cornea was touched six times with each filament, starting with the longest segment. A positive response was defined as blinking and retraction of the eye in reaction to at least three of the six tries. The longest segment yielding a positive response was used as the sensitivity threshold. Corneal sensitivity was measured in the morning (8 to 11 AM) before any other experimental handling.

### Ocular capsaicin sensitivity

Eye wiping behavior was measured in response to 100 μmol/L capsaicin (10 mg/ml stock solution in ethanol, diluted 1:328 in PBS right before use). Immediately after applying 2.5 μL of capsaicin solution onto both eyes, the mouse was placed in a separate cage and recorded with a camera placed above for at least 45 seconds. For analysis, a masked observer counted the number of eye wipes during the first 30 seconds using a slow playback speed.

### Corneal topical treatment with pravastatin or SR1001

After lacrimal gland excision surgery or Th1 skewing, mice were instilled 3 times per day with 5 μl/eye of 1 mg/ml pravastatin (P4498, Sigma-Aldrich, Buenos Aires, Argentina) or 1 mg/ml SR1001 (SML0322, Sigma-Aldrich) or 10% DMSO in saline as vehicle control. Stock solutions were prepared at 10 mg/ml in water (pravastatin) or DMSO (SR1001) and diluted in saline before use.

### Preparation and flow cytometry analysis of conjunctival cell suspensions

Conjunctivas were collected in serum-free RPMI 1640 medium, minced with scissors, digested with collagenase and DNAse, filtered, stained, and fixed as previously described^22,45^. The entire cell suspension resulting from one mouse was stained and acquired as one independent sample on a Cytek Northern Lights cytometer (Cytek, Fremont, CA, USA) and analyzed using FlowJo software (FlowJo v10.3, Treestar, Ashland, OR, USA).

### Collection of eye tissue for imaging

After euthanasia, enucleation was performed by gently proptosing the eye globe and cutting the optic nerve with curved scissors. The two eyes of each mouse were collected separately in ice-cold formaldehyde-containing buffer for 75 minutes, washed, and stored in methanol at -20°C until processed for staining. Mice were euthanized one at a time so that all ocular tissue was collected within 5 min of the time of death to ensure adequate corneal nerve preservation^46^.

### Corneal immunostaining and imaging

Eyes were processed as previously described^22,45^. After blocking, the dissected corneas were stained overnight with anti-tubulin β3, anti-mouse/human Ki-67, anti-mouse/human CD324 (E-cadherin) and anti-mouse F4/80 antibodies listed in Table 1. Image acquisition was performed with a FluoView FV1000 confocal microscope (Olympus, Tokyo, Japan) equipped with Plapon 60X/1.42 and UPlanSapo 20X/0.75 objectives. Z stacks spanning the entire corneal epithelium were acquired and analyzed at three different levels as described below^22,45^. For epithelial cell turnover analysis, a blind observer selected a single section from the Z-stack encompassing the basal epithelial cells and manually counted the number of Ki-67^+^ cells. For macrophage analysis, a Z projection encompassing 10 slices (1-μm step size) beneath the corneal epithelium was created, background corrected (30-μm rolling ball), and thresholded with ImageJ software before using the Analyze Particles tool (minimum size set to 250 μm^2^) to calculate the number of cells per field and their average size and circularity.

**Table 1.** Antibodies and other reagents.

| **Reagent/Antibody** | **Product #** | **Concentration/dilution/dose** | **Supplier** |
|---|---|---|---|
| Alexa Fluor® 488 antitubulin β3 | 801203 | 2.5-3.5 µg/ml | Biolegend (San Diego, CA, USA) |
| Alexa Fluor® 647 antimouse/human CD324 (Ecadherin) | 147308 | 2.5 µg/ml | Biolegend (San Diego, CA, USA) |
| Alexa Fluor® 594 antimouse/human Ki67 | 151214 | 2.5 µg/ml | Biolegend (San Diego, CA, USA) |
| Alexa Fluor® 647 antimouse/human F4/80 | 123122 | 2.5 µg/ml | Biolegend (San Diego, CA, USA) |
| Live/Dead Fixable Dead Cell Stain | L10119 | 1:500 in PBS | ThermoFisher (Buenos Aires, Argentina) |
| Pacific Blue anti-mouse CD45 | 157620 | 0.5 µl/100 µl | Biolegend (San Diego, CA, USA) |
| PE anti- mouse CD11b | 101208 | 0.5 µl/100 µl | Biolegend (San Diego, CA, USA) |
| APC anti- mouse CD11c | 117310 | 0.5 µl/100 µl | Biolegend (San Diego, CA, USA) |
| FITC anti-mouse I-A/I-E | 107606 | 0.5 µl/100 µl | Biolegend (San Diego, CA, USA) |
| PE/Cy7 anti-mouse F4/80 | 157308 | 0.5 µl/100 µl | Biolegend (San Diego, CA, USA) |
| Brilliant Violet 605 antimouse CD64 | 139323 | 0.5 µl/100 µl | Biolegend (San Diego, CA, USA) |
| Brilliant Violet 421 antimouse Ly6G | 127627 | 0.5 µl/100 µl | Biolegend (San Diego, CA, USA) |

### Quantification of corneal nerve morphology

Nerve analysis was performed at three levels of the epithelium using ImageJ as previously described^45^. For subapical nerve terminals, we selected the first section located entirely beneath the apical epithelial squames (1 to 1.5 µm deep), subtracted the background (10-pixel rolling ball radius), thresholded the image, and measured the percentage of area occupied by nerve endings. For mid-epithelial nerve terminals, we selected the middle section (60× objective) between the most apical and most basal sections of each stack, subtracted the background (10-pixel rolling ball radius), and a masked observer counted the nerve endings with the Cell Counter function. Data are expressed as terminals per 60× field (0.045 mm²). For subbasal nerve complexity, a maximum intensity projection of the 10 sections encompassing the subbasal nerve mat was generated, the background was subtracted (50-pixel rolling ball radius), and the image was thresholded. Ten concentric circles with a 10-µm radius step were then traced at the center of the final image with the ImageJ Sholl plugin, and the sum of intersections with β3-tubulin^+^ nerves across all circles was used for analysis. To summarize overall intraepithelial innervation, each of the three measures was converted to a z-score and the composite nerve index was calculated as the mean of the three z-scores for each mouse and region.

### Trigeminal ganglia cell culture and IFNγ treatment

Each dissected trigeminal ganglion was placed in 1 mL of DMEM/F12 (Gibco, Thermo Fisher Scientific, Waltham, MA, USA) and then incubated for 60 min at 37 °C in 1 mL of enzyme solution containing collagenase type II (0.5 mg/ml; Gibco), DNase I (0.2 mg/ml; DN25, Sigma-Aldrich, St. Louis, MO, USA) and 1× trypsin (Gibco) in Neurobasal medium (Gibco, Thermo Fisher Scientific, Waltham, MA, USA). After 45 min, the tissue was homogenized by pipetting with a P1000 tip and a Pasteur pipette. After 60 min, the suspension was centrifuged, and each pellet was resuspended in 200 µl of complete Neurobasal medium (10% fetal calf serum, glutamine, penicillin-streptomycin) and distributed onto poly-D-lysine-treated (Sigma-Aldrich) 35-mm imaging dishes (Ibidi, Germany, cat #80411). Cultures were kept at 37 °C in a humidified atmosphere with 5% CO for 96 h to allow neurite outgrowth. Recombinant IFNγ or IL-17 (50 ng/ml, BioLegend) was then added for 48 h. Cells were fixed and stained for β3-tubulin before imaging. Neurites were traced with ImageJ’s NeuronJ plugin by an observer masked to treatment, and the mean and total (sum) neurite length per culture were calculated. Each data point represents one independent culture.

### RNA isolation from trigeminal ganglia and RNA-seq analysis

### RNA isolation

The trigeminal ganglia were dissected after killing and cardiac perfusion with PBS to remove contaminating blood cells^47^, collected in ice-cold TRI Reagent and stored at −80 °C until processing. For RNA isolation, each sample (containing both trigeminal ganglia from one mouse) was homogenized in 1 ml of TRI Reagent, and then, 0.2 ml of isopropanol was added. After centrifugation, RNA was purified from the aqueous phase using the Direct-zol RNA MiniPrep kit (R2052, Zymo Research) following the manufacturer’s instructions. The concentration and purity of RNA were assessed with a NanoDrop 1000 spectrophotometer (ThermoFisher Scientific).

### Sequencing

RNA sequencing was performed by NovoGene on the Illumina NovaSeq platform, generating 150-bp paired-end reads. Reads were mapped to the mouse reference genome (GRCm38/mm10) with STAR v2.7.11a, and reads per gene were counted with featureCounts. Each sample contained both trigeminal ganglia from one mouse, collected 4 days after the first cytokine injection (Ct, IFNγ, IL-17; n=3 mice per group) or at day 30 after immunization (isotype vs. anti-IFNγ; n=3 mice per group).

### Differential expression

Analyses were performed in R with DESeq2 on protein-coding genes. RIKEN cDNA clones, predicted gene models (Gm) and vomeronasal, taste, trace-amine and olfactory receptor genes were excluded, and genes were kept if they had ≥5 reads in at least 3 samples. Counts from duplicated gene symbols were summed. Because dissections carry variable amounts of adjacent tissue, each sample was scored for blood, skeletal muscle, pituitary, lens, skin and adipose markers (mean z-scored expression per panel), and the mean of the six scores was included as a covariate (design: contamination score + treatment). Treatments were compared with Ct using Wald tests, log2 fold changes were shrunk with the "normal" estimator, and P values were adjusted by the Benjamini-Hochberg method. Contamination-marker genes were excluded from the GSEA ranking and from heatmap gene selection.

### Visualization

Principal component analysis used variance-stabilized counts (top 500 most variable genes). For display, the contamination score was removed with limma removeBatchEffect, with treatment protected. Heatmaps show variance-stabilized expression z-scored per gene across samples and averaged per group, with genes hierarchically clustered (Ward.D2, Euclidean distance) on the group-mean pattern.

### Gene set enrichment

Gene set enrichment analysis was run with fgsea on the 50 MSigDB Hallmark gene sets (mouse gene symbols, msigdbr), with genes ranked by the unshrunken DESeq2 Wald statistic after removal of contamination-marker genes. Gene sets of 10–500 genes were tested with fgsea’s adaptive multilevel splitting algorithm (initial 1,000 permutations, seed 1). P values were adjusted by the Benjamini-Hochberg method, and gene sets with adjusted P < 0.05 were considered significant. Direction is reported as normalized enrichment score (NES).

### Analysis of public transcriptomic datasets

#### Corneal afferent single-cell dataset

The SMART-seq count matrix of retrogradely labeled cornea-innervating trigeminal neurons^48^ (281 cells from five mice) was analyzed in R with Seurat v5. Cells were retained if they had ≥1,500 detected genes, ≤10% mitochondrial reads and ≥3 counts across neuronal markers (*Snap25*, *Rbfox3*, *Slc17a6*, *Tubb3*, *Stmn2*, *Syt1*), leaving 246 cells. Contamination was scored as the share of marker counts per million (CPM) coming from contaminant genes (*Ptprc*, *Lyz2*, *C1qa*, *Apoe*, *Fabp7*, *Sparc*) relative to contaminant plus neuronal markers, and cells above the median+3 median absolute deviations were removed, leaving 164 cells for the main analysis. Data were log-normalized, and the 3,000 most variable genes were used for principal component analysis. Cells were clustered on the first 20 components (resolution 0.8). Clusters were named from the expression of *Trpv1*, *Calca*, *Tac1*, *Gfra3*, *Trpm8*, *Piezo2*, *Scn10a* and *Nefh* (mechanosensitive, peptidergic, cold-sensitive and other peptidergic neurons). A gene was considered detected in a cell when its expression was ≥3 CPM. We calculated the percentage of neurons detecting the IFNγ receptor chains (*Ifngr1*, *Ifngr2*) and downstream pathway genes (*Jak1*, *Jak2*, *Stat1*, *Irf9*), and the IL-17 receptor chains (*Il17ra*, *Il17rc*, *Il17rd*, *Il17re*) and signaling adaptors (*Traf3ip2*, *Traf6*), overall and per cluster. Neurons were considered able to sense each cytokine when both receptor chains were detected (*Ifngr1* + *Ifngr2*; *Il17ra* + *Il17rc*), and this percentage was also calculated per mouse.

#### Dry eye corneal neuron dataset

Bulk Smart-seq2 reads from FACS-sorted cornea-innervating trigeminal neurons of dry eye and control mice^49^ (n=3 per group) were re-aligned with STAR and quantified with featureCounts. Protein-coding genes were analyzed with DESeq2 and fgsea on the Hallmark gene sets as described above.

## Statistical analysis

Data are shown as mean ± SEM, and each data point represents one animal unless stated otherwise. All tests were two-tailed with α=0.05. Experiments were repeated at least twice; data from independent experiments were pooled, and experiment was included as a factor in the models indicated below.

### Simple comparisons

(dye uptake, Ki67, macrophage morphology, flow cytometry, neurite length) were done in GraphPad Prism 9: one-way ANOVA with Dunnett’s post hoc test against control for three groups, and unpaired t-tests for two groups.

The following analyses were done in R version 4.6.1:

### Corneal sensitivity

Values from both eyes were averaged per mouse, as eye had no effect. Mechanosensitivity thresholds and capsaicin responses were analyzed with linear mixed-effects models including treatment, day and their interaction as fixed effects and mouse nested within experiment as random intercepts. Sex was tested and, having no significant effect, removed from the final models. Estimated marginal means and contrasts (emmeans) were used to compare each treatment with control, with Dunnett’s adjustment, and day-to-day changes within groups. The combined mechanosensitivity (day 5) and capsaicin (day 4) phenotype was analyzed per mouse by MANOVA with Pillai’s trace, comparing each cytokine with control.

### Corneal nerve morphology

Each measure (subapical area, mid-epithelial fiber density, subbasal intersections) was analyzed per level with linear mixed-effects models including treatment, region (central vs. paracentral) and experiment as fixed effects and mouse as a random intercept. Treatment × region interactions were tested to assess whether effects differed by location. To compare effects across levels, measures were standardized, and effects are reported as differences in SD units with 95% confidence intervals; the same model was applied to the composite nerve index. Contrasts were IFNγ vs. control and IL-17 vs. control (Dunnett-adjusted) in the cytokine delivery experiment, and anti-IFNγ vs. isotype in the neutralization experiment.

## Results

### 1. Validation of the subconjunctival IFNγ and IL-17 delivery model for assessing cytokine-mediated ocular surface effects

Corneal nerve abnormalities, i.e., neuropathy, underlie some of the most disabling symptoms in dry eye^3^, a disease where ocular surface inflammation and tissue damage are sustained by local Th1/Th17-predominant T cell-driven adaptive immunity^6–8^. We had previously established that Th1 CD4+ T cell activation in the ocular surface leads to corneal neuropathy in mice^22^, but the downstream pathways involved remained uncharacterized. Here, we hypothesized that IFNγ, a Th1 effector cytokine produced by effector CD4+ and CD8+ T cells, promotes corneal nerve pathology. To test this, we delivered saline, IFNγ, or IL-17A, the key Th17 effector cytokine, into the subconjunctival space of mice on days 1 and 3 (Figure 1A), and two days later we analyzed the ocular phenotype. Cytokine dose (150 ng/eye) was chosen as the lowest within the previously published range (50-1000 ng)^12,14,50,51^ that yielded consistent results. Gross examination revealed no appreciable eye differences across treatments (not shown). We assessed corneal epithelial barrier integrity by fluorescent dye uptake (a clinical test for corneal epithelial damage): there was no change from baseline levels and all three groups were comparable after 4 days, indicating no clinically evident epitheliopathy (Figure 1B-C). However, IFNγ-treated but not IL-17-treated mice had significantly more proliferating (Ki67+) cells in the corneal basal epithelial layer (Figure 1D-E), indicating that IFNγ but not IL-17 increased cell turnover without disrupting barrier function in our system. Next, we confirmed that cytokine delivery reached the cornea by analyzing stromal macrophages. In the central cornea, stromal macrophages were more abundant, larger, and more elongated in IFNγ-treated than in IL-17-treated or control mice (Figure 1F-G). We also analyzed conjunctival cells by flow cytometry for additional signs of the cytokines’ effects. Conjunctival macrophages (CD45+ CD11b+ F4/80+ Ly6G- cells) in IFNγ-treated mice showed higher MHC-II expression than in control mice (Figure 1H-I), consistent with this cytokine’s well-described effect on macrophage phenotype^52^. By contrast, IL-17-treated conjunctival tissue had more neutrophils (CD45+ CD11b+ F4/80- Ly6G+ cells) than saline-treated mice (Figure 1J-K), in line with IL-17’s known role in conjunctival neutrophil recruitment^22,53^. Collectively, these findings show that the cytokines reached both corneal and conjunctival tissue after subconjunctival delivery, thus validating the model for studying their effect on corneal nerves.

**Fig. 1.**
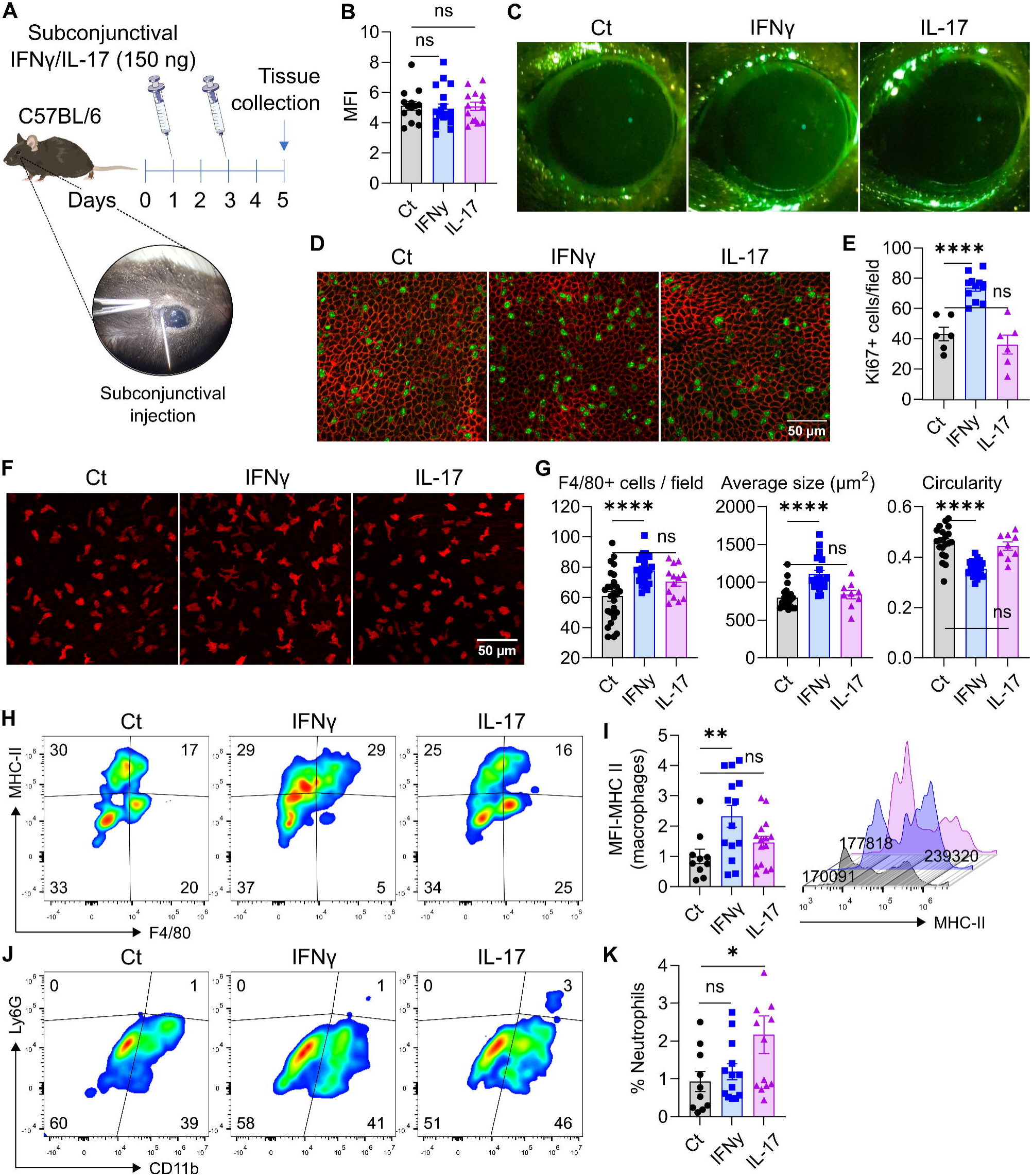
**Local delivery of IFNγ or IL-17 alters the ocular surface microenvironment. A)** Experimental design: C57BL/6 mice received subconjunctival injections of IFNγ, IL-17 (150 ng/eye) or saline (Ct) on days 1 and 3, and tissues were collected on day 5. **B)** Mean fluorescence intensity (MFI) and **C)** representative images of corneal dextran-fluorescein uptake measured on day 4. **D)** Representative micrographs and **E)** quantification of proliferating cells (Ki67+, green) within the epithelial (E-cadherin, red) basal layer of corneal wholemounts. **F)** Representative micrographs of corneal macrophages (F4/80+, red) and **G)** number of cells per field, average size, and circularity. **H)** Representative flow cytometry dot plots (MHC-II vs. F4/80) of conjunctival CD45+ cells and **I)** cumulative MHC-II MFI (median) and representative histograms of macrophages (CD45+ CD11b+ F4/80+ Ly6G-) from all groups. **J)** Representative dot plots (Ly6G vs. CD11b) and **K)** proportion of conjunctival neutrophils (CD45+ CD11b+ F4/80- Ly6G+ cells). Bars show mean ± SEM; each point is one mouse. Data are pooled from three independent experiments (n=6–8 mice/group/experiment). One-way ANOVA with Dunnett’s test vs. Ct. * p<0.05, ** p<0.01, **** p<0.0001; ns, not significant.

### 2. Ocular IFNγ but not IL-17 reproduces inflammation-associated corneal nerve functional and structural changes

Having established a valid model for evaluating the ocular surface effects of IFNγ and IL-17, we compared their specific impact on corneal nerves. Corneal nerve fibers can be grouped functionally into mechanoreceptors, polymodal nociceptors and cold thermoreceptors^2^. We focused first on mechanosensitivity (Figure 2A), the most frequently explored sensory modality in mouse models and the clinic^54^. Corneal mechanosensitivity dropped after the first injection in all three groups (even in mice receiving saline, day 0 vs. 3 in Ct mice: p<0.0001), but it did not decrease further in Ct and IL-17-treated mice (day 3 vs. 5 in Ct mice: p=0.99). This reduction was probably due to ocular surface inflammation induced by the injection procedure. However, IFNγ-treated mice had lower corneal mechanosensitivity than Ct and IL-17-treated mice at both timepoints, indicating an additional, cytokine-specific effect. Next, we measured ocular sensitivity to capsaicin, which specifically activates TRPV1 receptors expressed in corneal polymodal nociceptive fibers. Following the opposite pattern of mechanosensitivity thresholds, sensitivity to capsaicin (a TRPV1 agonist, Figure 2B) increased in all groups after two injections (day 0 vs. day 4 in Ct mice: p=0.04), but more so in IFNγ-treated mice. IL-17-treated mice showed a non-significant upward trend in capsaicin sensitivity (p=0.10), whereas their mechanosensitivity showed no change from Ct mice (p=0.84). For both sensory modalities, sex had no significant effect. Bivariate analysis (Figure 2C) confirmed a distinguishable dual-modality phenotype induced by IFNγ (Ct vs IFNγ: Pillai=0.62, p=0.0002) but not by IL-17 (Ct vs IL-17: Pillai=0.21, p=0.22). Altogether, these findings showed that IFNγ but not IL-17 induced corneal nerve dysfunction, and the pattern (decreased mechanosensitivity and capsaicin hypersensitivity) was consistent with what we had previously observed in an aqueous-deficient dry eye model^23,45,55^. Next, we examined nerve morphology throughout the corneal epithelium after 5 days of cytokine exposure (Figure 2D-E). IFNγ-treated mice showed a trend towards shorter subapical endings beneath the superficial epithelial cells and fewer mid-epithelial vertical fibers (p=0.03); these mice also exhibited a non-significant downward trend in subbasal nerve complexity. By contrast, IL-17 had no discernible effect on fiber morphology across the three levels tested. The impact of IFNγ exposure was more evident when overall intraepithelial nerve morphology was considered (IFNγ vs Ct: -0.24 SD, p=0.03), while IL-17 treatment remained non-significant (Figure 2E). Also, IFNγ had a greater impact on the central than on peripheral corneal nerve fibers (Figure 2F). As for the functional measurements, sex had no effect on corneal nerve morphology in response to cytokine exposure. Overall, these findings show that IFNγ, but not IL-17, exposure leads to functional and morphological changes in corneal nerve fibers.

**Fig. 2.**
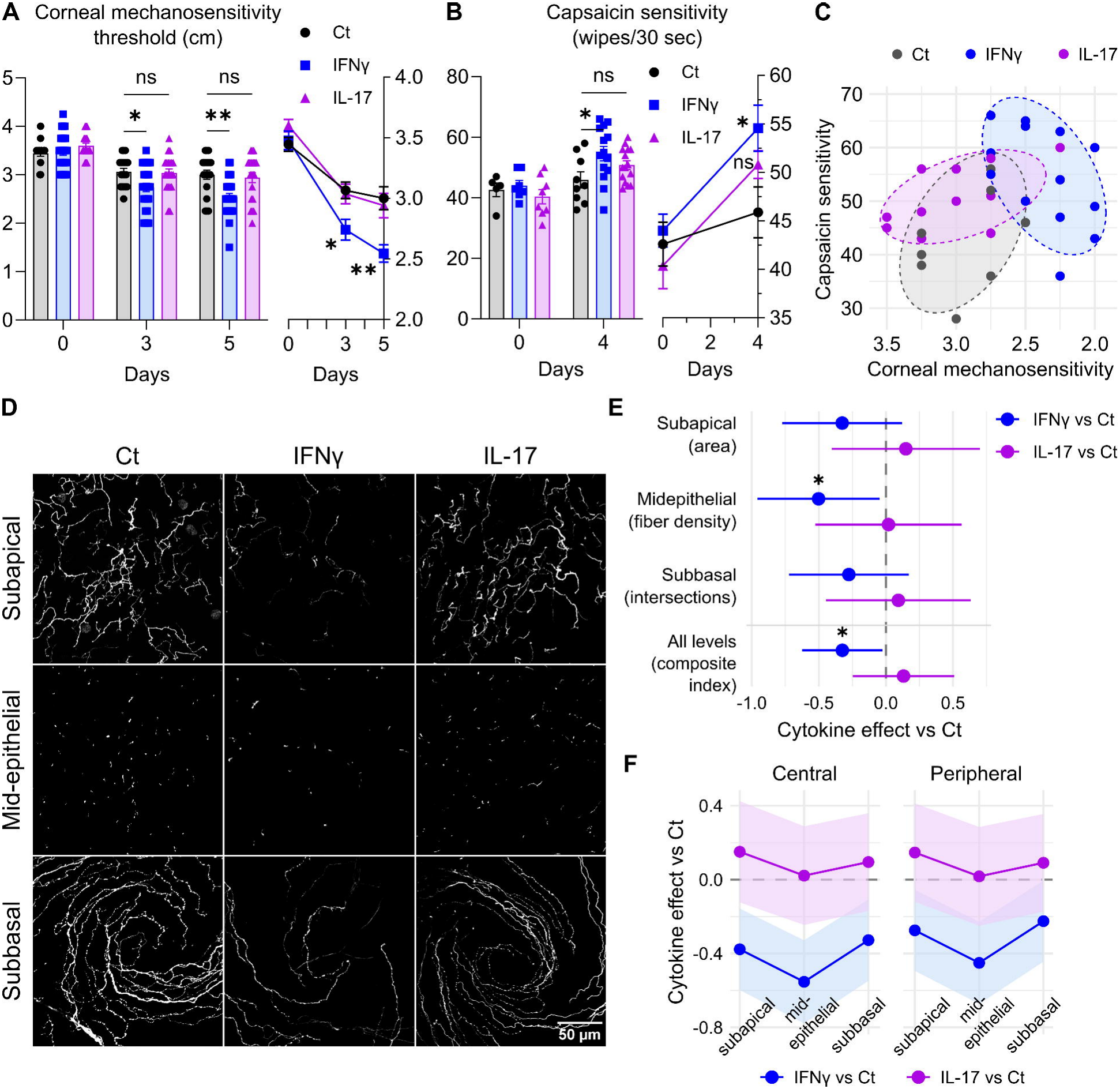
**Ocular delivery of IFNγ, but not IL-17, induces corneal nerve functional and structural changes. A)** Corneal mechanosensitivity threshold (shorter filament length indicates lower sensitivity) on days 0, 3 and 5 and **B)** capsaicin-evoked eye wipes in 30 s on days 0 and 4 in mice treated with IFNγ, IL-17 or saline (Ct), shown as individual data points (left) and overall progression curves (right). **C)** Bivariate analysis of day-5 mechanosensitivity vs. day-4 capsaicin sensitivity per mouse; ellipses enclose 68% of each group. **D)** Representative micrographs of anti-tubulin βIII-stained corneal wholemounts 5 days after injection. **E)** Cytokine effect vs. Ct (SD units, 95% CI) on subapical nerve-ending area, mid-epithelial fiber density, subbasal intersections and composite nerve index (higher values indicate more nerve fibers). **F)** Cytokine effect vs. Ct at each level in the central and peripheral cornea (SD units ± SE). Data are mean ± SEM; each point is one mouse (n=6-8 mice/group from 3 experiments). Linear mixed-effects models with Dunnett’s test vs. Ct were used for A, B, E and F, and MANOVA (Pillai’s trace) for C. * p<0.05, ** p<0.01; ns, not significant.

Next, we examined the transcriptomic profile of the trigeminal ganglion, where cornea-innervating neurons reside, by bulk RNA-seq (Figure 3). Relative to Ct samples, IFNγ-treated samples clustered farther away than IL-17 samples (Figure 3A), suggesting more transcriptional divergence. Nonetheless, only a few genes passed the prespecified false discovery rate for differential expression (Figure 3B), possibly because cornea-innervating neurons represent <2% of trigeminal ganglion neurons^56^. Therefore, we focused on pathway-level changes using Gene Set Enrichment Analysis (Figure 3C) to increase sensitivity and robustness^57,58^. The most significantly affected biological processes in IFNγ samples were IFNγ- and IFNα-associated responses and allograft rejection, although these transcriptomic signatures were downregulated relative to Ct samples. Following the same pattern, two of the most significantly downregulated processes in IL-17 samples were epithelial-mesenchymal transition and TNF signaling via NFκB, two pathways associated with IL-17 signaling. Altogether, these findings show that corneal sensory fibers sensed ocular surface delivery of both IFNγ and IL-17, as evidenced by the trigeminal ganglion transcriptomic responses; however, only IFNγ reproduced the pathological corneal nerve phenotype that we and others previously observed in dry eye^23,44,45,55,59–62^.

**Fig. 3.**
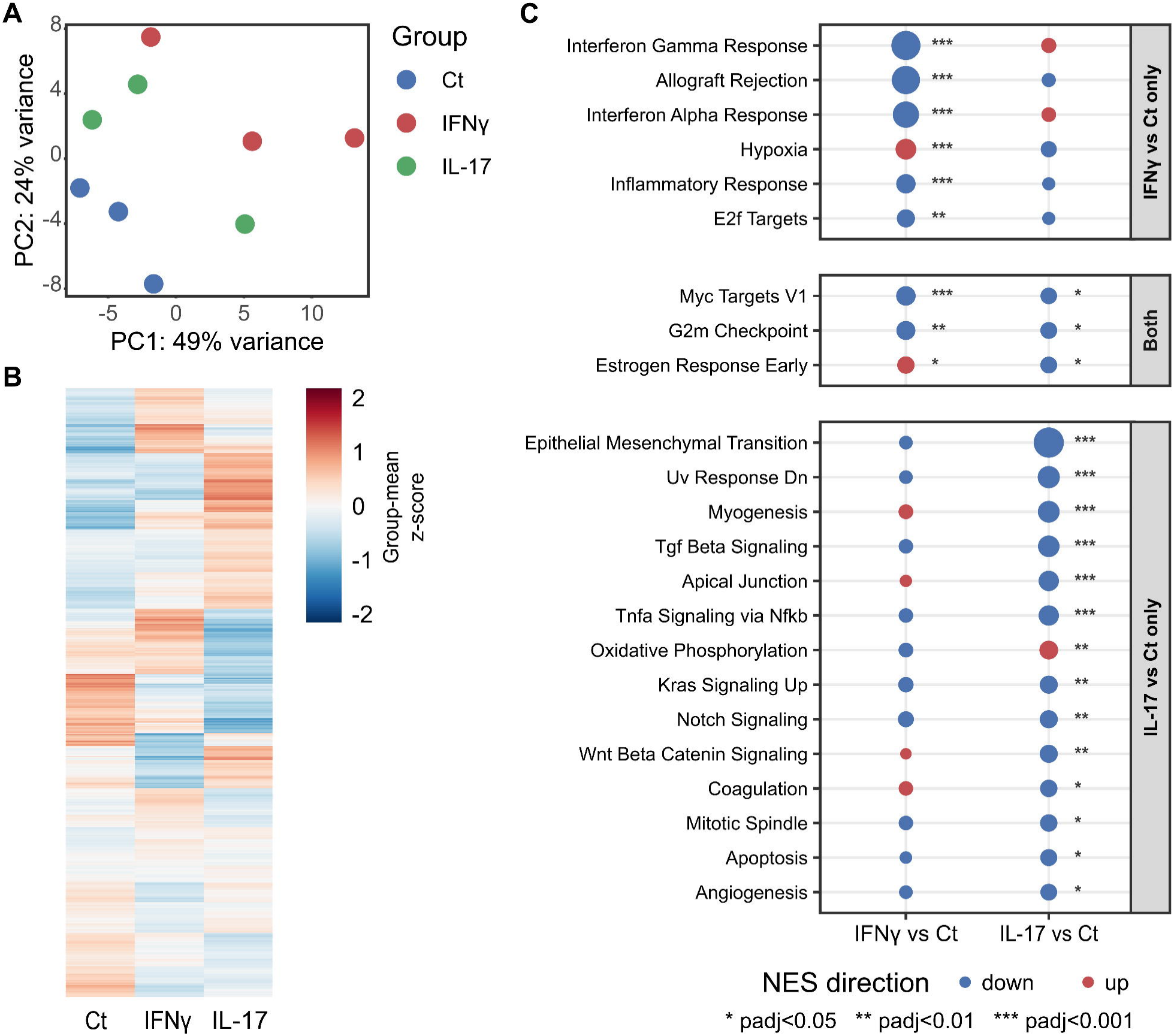
Ocular delivery of either cytokine is sensed in the trigeminal ganglion. Bulk RNA-seq of trigeminal ganglia harvested 4 days after the first subconjunctival injection of IFNγ, IL-17 or saline (Ct) in wild-type mice as detailed in Figure 1. **A)** Principal component analysis of the samples (n=3 per group). **B)** Heatmap of all filtered genes (about 14,770) across the three groups. Expression levels are represented as group-mean z-scores (red, higher; blue, lower expression relative to the mean). **C)** Gene set enrichment analysis (Hallmark gene sets) of IFNγ- and IL-17-treated samples vs. Ct. Dot color indicates the direction of the normalized enrichment score (NES; blue, down; red, up) and dot size scales with −log10 adjusted p (capped at 20). Gene sets are grouped by significance in IFNγ only, IL-17 only, or both. * adj. p<0.05, ** adj. p<0.01, *** adj. p<0.001.

### 3. IFNγ, but not IL-17, induces neurite retraction in trigeminal neurons

Because both IFNγ and IL-17 induced a trigeminal ganglion transcriptomic response when delivered to the ocular surface, we hypothesized that trigeminal sensory neurons might respond directly to these cytokines. To test this, we cultured adult trigeminal ganglion cell suspensions for 4 days to allow neurite outgrowth from the dissociated neurons, and then we assessed the effect of adding either cytokine (Figure 4A). After 48 h, neurons in IFNγ-supplemented cultures had shorter, wider neurites, whereas IL-17 had no discernible effect on neurite morphology compared to control cultures (Figure 4B-D). These in vitro findings agreed with the *in vivo* data, supporting the hypothesis that ocular IFNγ might directly induce axonal retraction in the cornea-innervating sensory neurons. Therefore, we explored whether trigeminal sensory neurons express receptors for IFNγ and IL-17 by interrogating a publicly available transcriptomic dataset of corneal afferents^48^ (Figure 4E and 4F). Transcripts for *Ifngr1* and *Ifngr2*, the α and β chains that make up the IFNγ receptor, as well as for the downstream canonical JAK-STAT pathway associated with IFNγ signaling^63^, were detected in >80% of all cornea-innervating trigeminal neurons. Expression of IL-17 receptor genes was more sparse, with <10% of corneal afferents with detectable copies of both *Il17ra* and *Il17rc*, the α and γ chains in the IL-17 receptor heterotrimer^64^. However, *Il17ra*/*Il17rc* coexpression almost reached 20% in peptidergic Trpv1+ neurons, and the expression of downstream IL-17 signaling genes *Traf3ip2* and *Traf6* was higher in all neurons. Next, we reanalyzed another publicly available dataset of cornea-innervating trigeminal neurons from mice with DED^49^ (Figure 4G). Compared to control mice, targeted Gene Set Enrichment Analysis identified upregulation of the IFNγ signaling and TNF/NFκB pathways, the latter of which is associated with IL-17 signaling among other stimuli. Collectively, these findings support the hypothesis that corneal afferents are able to directly sense IFNγ, and possibly IL-17, and that both signaling pathways are active in these neurons in the setting of ocular surface inflammation.

**Fig. 4.**
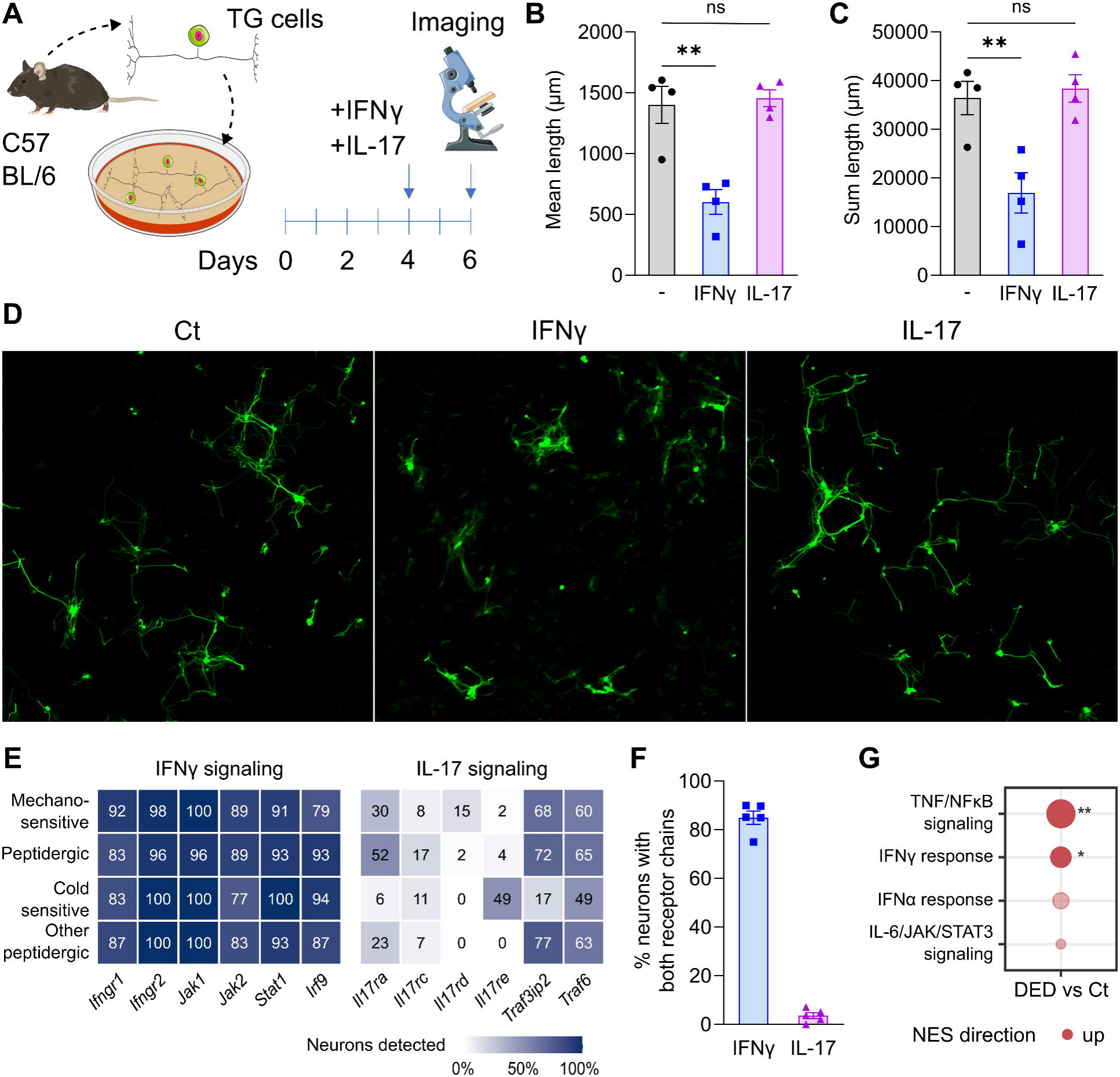
**IFNγ, but not IL-17, induces neurite retraction in cultured trigeminal neurons, which express the IFNγ receptor. A)** Experimental design: trigeminal ganglion cell cultures were established on day 0, treated with IFNγ or IL-17 (50 ng/ml) on day 4 and fixed and processed for imaging on day 6. **B)** Mean and **C)** total (sum) neurite length per culture, and **D)** representative micrographs of anti-tubulin βIII staining. Bars show mean ± SEM; each point is one independent culture (n=4 per group). **E)** Percentage of cornea-innervating neurons in each neuronal cluster detecting IFNγ and IL-17 pathway genes (≥3 counts per million) and **F)** percentage of neurons detecting both receptor chains (*Ifngr1* and *Ifngr2*, or *Il17ra* and *Il17rc*) in a single-cell dataset of corneal afferents (164 neurons from five mice); each point in F is one mouse. **G)** Gene set enrichment analysis (Hallmark) of cornea-innervating neurons from dry eye vs. control mice (n=3 per group); red indicates upregulation (NES). One-way ANOVA with Dunnett’s test vs. untreated cultures (B, C). * p<0.05, ** p<0.01 (adj. p in G); ns, not significant.

### 4. Ocular IFNγ neutralization prevents immune-driven corneal neuropathy

After confirming that direct IFNγ delivery to the ocular surface induces corneal neuropathy, we hypothesized that this cytokine promotes corneal nerve abnormalities in the context of ocular immune activation. To test this, we used our previously validated model of immune-mediated corneal neuropathy in which activation of an antigen-specific adaptive immune response is the sole driver of ocular surface inflammation^22^, and evaluated the effect of IFNγ neutralization. Mice were immunized with an exogenous antigen (ovalbumin -OVA-) plus a strong adjuvant, and challenged three weeks later by daily ocular administration of OVA-containing eye drops over 10 days in combination with subconjunctival delivery of either anti-IFNγ or isotype control (Iso) antibody every 3 days (Figure 5A). In line with our previous findings, neither group developed signs of corneal epithelial barrier disruption as measured by fluorescent dye uptake (Figure 5B-C). Nonetheless, antibody-based IFNγ neutralization was effective and reached the cornea, as anti-IFNγ-treated mice had fewer and larger stromal macrophages than isotype-treated mice (Figure 5D-E). As previously reported, isotype-treated mice experienced a progressive decline in corneal mechanosensitivity, which targets mainly corneal mechanonociceptors, and an increase in the ocular response to capsaicin, which stimulates polymodal nociceptors (Figure 5F-G). This functional pattern was the same as that observed after ocular IFNγ delivery in mice (Figure 2C). By contrast, anti-IFNγ-treated mice showed no change in corneal mechanosensitivity or capsaicin sensitization (only a small, non-significant trend) relative to baseline values. Consistently, we observed nerve abnormalities in isotype-treated mice at the three previously analyzed levels of corneal intraepithelial innervation (Figure 5H): a reduction in the area occupied by subapical nerve endings (non-significant trend), fewer mid-epithelial axons, and reduced complexity of the subbasal nerve plexus (Figure 5I). Anti-IFNγ-treated mice, however, showed no such changes, with values closely matching those of untreated mice. As occurred in the cytokine delivery experiment, the impact of IFNγ neutralization was stronger when overall intraepithelial nerve morphology was considered (Figure 5I) and more marked in the central cornea across all depths (Figure 5J).

**Fig. 5.**
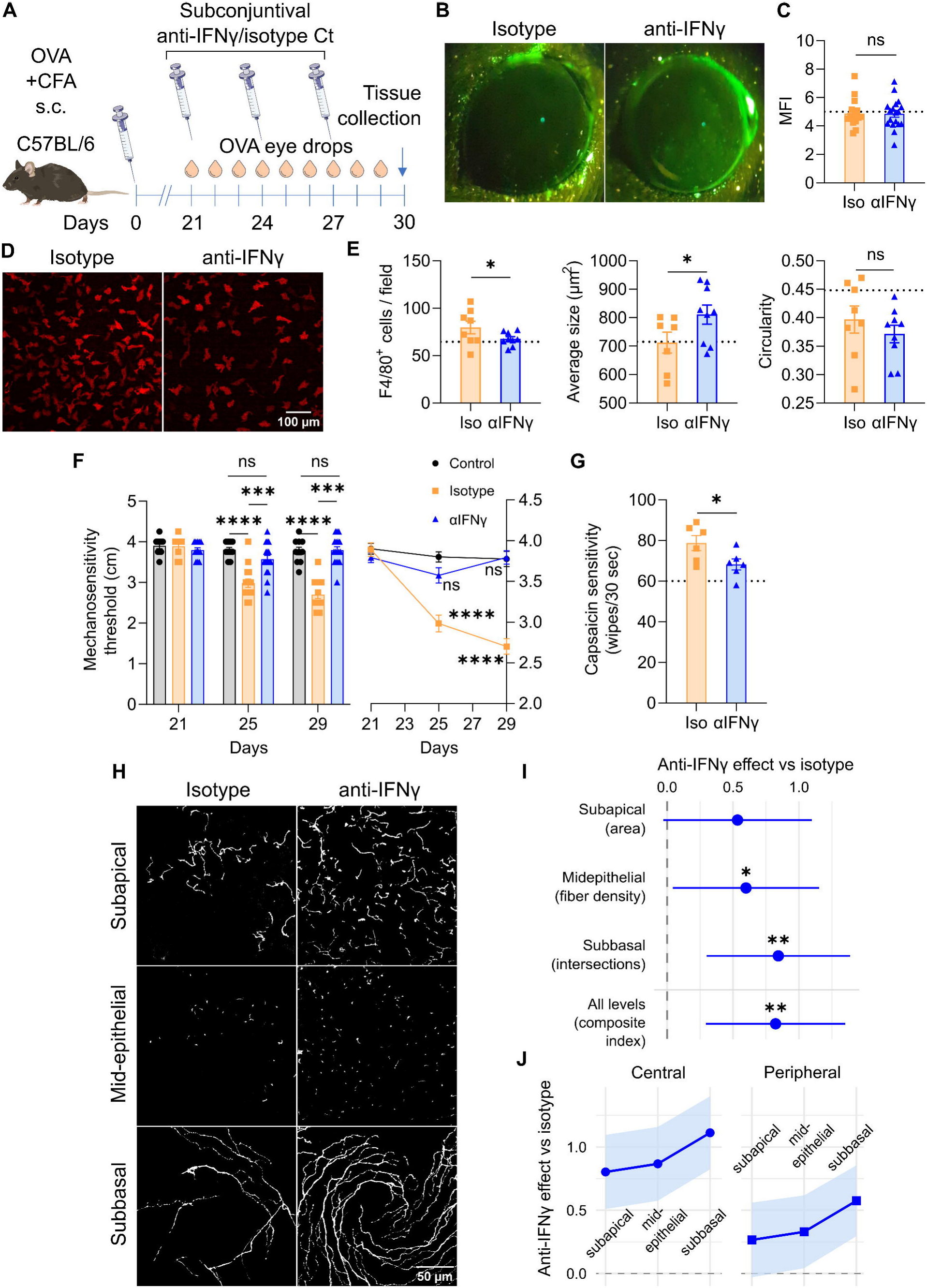
**IFNγ neutralization prevents corneal neuropathy in a Th1-driven model of ocular surface inflammation. A)** C57BL/6 mice were immunized with ovalbumin (OVA) in complete Freund’s adjuvant (CFA) on day 0 to induce a Th1-skewed immune response. Three weeks later (day 21), mice received daily OVA eye drops and subconjunctival injections of anti-IFNγ or isotype antibody every 3 days for 10 days, and tissues were collected on day 30. **B)** Representative images and **C)** MFI of corneal dextran-fluorescein uptake measured on day 29. **D)** Representative micrographs of corneal macrophages (F4/80+, red) and **E)** number of cells per field, average size, and circularity. **F)** Corneal mechanosensitivity on days 21, 25 and 29, shown as individual data points (left) and overall progression curves (right), and **G)** capsaicin-evoked eye wipes in 30 s on day 29. **H)** Representative micrographs of anti-tubulin βIII-stained corneal wholemounts at the three epithelial levels on day 30. **I)** Anti-IFNγ effect vs. isotype (SD units, 95% CI) on subapical nerve-ending area, mid-epithelial fiber density, subbasal intersections, and composite nerve index. **J)** Anti-IFNγ effect vs. isotype at each level in the central and peripheral cornea (SD units ± SE). Dotted lines in B–G indicate the mean of untreated control mice. Bars show mean ± SEM; each point is one mouse. Data are pooled from 3 independent experiments (n=6-8 mice/group/experiment). Unpaired Student’s t test for C, E and G; linear mixed-effects models for F and I. * p<0.05, ** p<0.01, *** p<0.001, **** p<0.0001; ns, not significant.

In the same immune-mediated corneal neuropathy model, we explored an alternative strategy to circumvent the inflammatory effect of repeated subconjunctival injections (Figure 6A): topical delivery (via eye drops) of pravastatin, a small-molecule inhibitor of CIITA activation, one of the key events in IFNγ’s transcriptional program^65,66^. As with antibody-based IFNγ neutralization, there were no differences in corneal barrier function (Figure 6B-C). Pravastatin reached the corneal stroma, as evidenced in the smaller, more circular stromal macrophages (Figure 6D-E). Consistently, IFNγ signaling inhibition ameliorated the dysfunctional pattern (decreased corneal mechanosensitivity and increased capsaicin sensitivity) associated with immune-mediated neuropathy (Figure 6F-G). However, topical pravastatin was insufficient to prevent morphological changes in corneal nerve fibers (Figure 6H-I), which could be ascribed to the drug’s short half-life or to events occurring downstream of IFNγ signaling yet upstream of CIITA activation. At any rate, these findings lend further support to the hypothesis that IFNγ signaling specifically drives corneal nerve dysfunction associated with ocular surface inflammation.

**Fig. 6.**
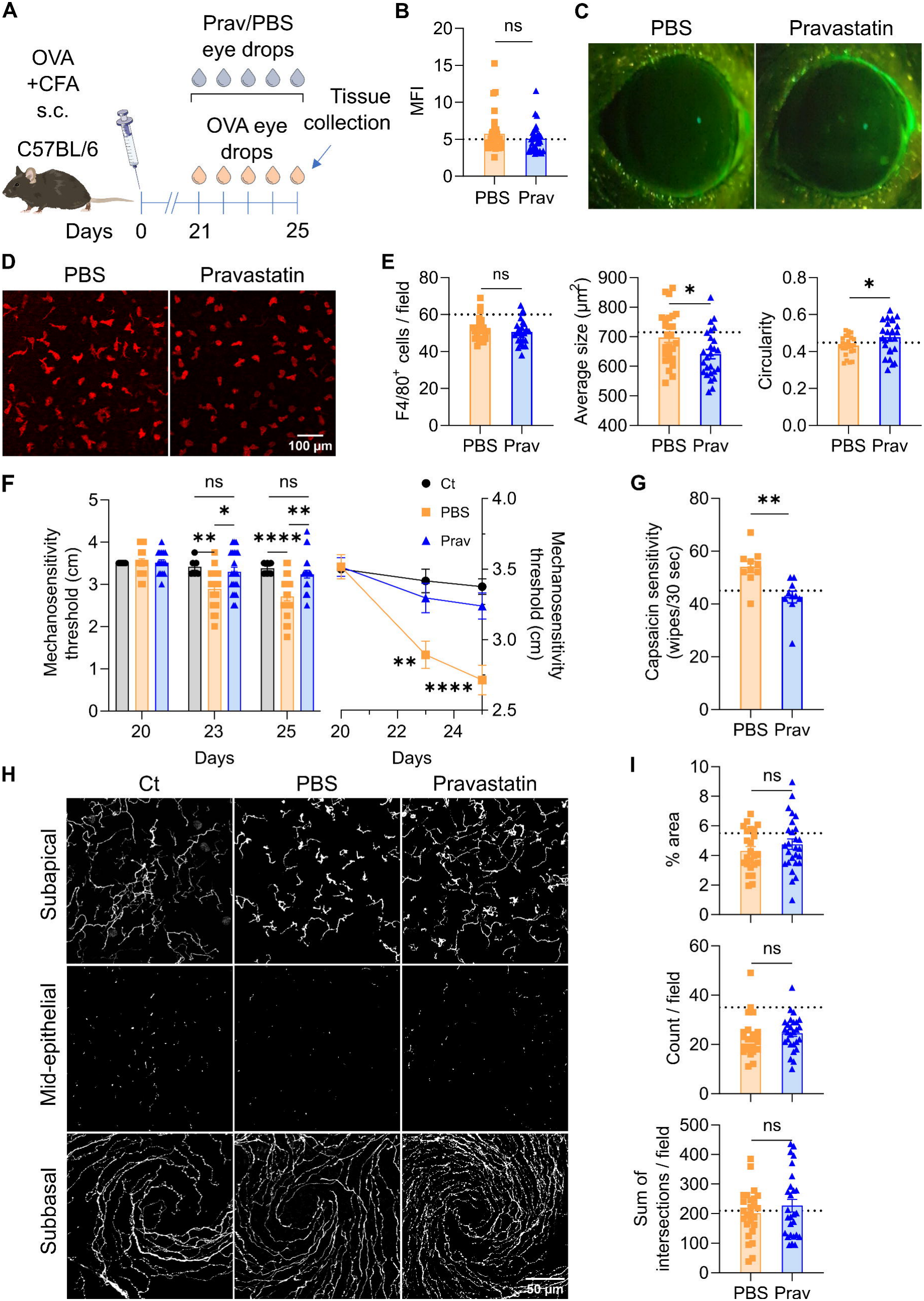
Topical pravastatin ameliorates corneal nerve dysfunction in the Th1-driven model. **A)** Mice were immunized with OVA in CFA (day 0) and, from day 21, received daily OVA eye drops together with PBS or pravastatin eye drops three times daily for 5 days. **B)** MFI and **C)** representative images of corneal dextran-fluorescein uptake. **D)** Representative micrographs of corneal macrophages (F4/80+, red) and **E)** number of cells per field, average size, and circularity. **F)** Corneal mechanosensitivity on treatment days 20, 23 and 25, shown as individual data points (left) and overall progression curves (right), and **G)** capsaicin-evoked eye wipes in 30 s. **H)** Representative micrographs of anti-tubulin βIII-stained corneal wholemounts at the three epithelial levels analyzed (subapical, mid-epithelial, subbasal) in untreated (Ct), PBS- and pravastatin-treated mice, and **I)** subapical nerve-ending area, mid-epithelial nerve-ending count and subbasal intersections. Dotted lines indicate the mean of untreated control mice. Bars show mean ± SEM; each point is one mouse/field (n=6-8 mice/group, 2-3 pooled experiments). Unpaired Student’s t test for B, E, and G; linear mixed-effects model with Dunnett’s test for F and I (with mouse as a random effect). * p<0.05, ** p<0.01, **** p<0.0001; ns, not significant.

Next, we focused on the effects of IFNγ neutralization beyond the terminal axons of cornea-innervating fibers. To this aim, we examined the trigeminal ganglia of isotype and anti-IFNγ-treated mice by bulk RNA-seq (Figure 7A). Ocular IFNγ neutralization induced a detectable transcriptomic signature (Figure 7B), with 65 differentially expressed genes (46 up- and 19 downregulated). Exploration of pathway-level changes using Gene Set Enrichment Analysis showed that the most significantly affected biological processes in anti-IFNγ-treated samples were IFNγ- and IFNα-associated responses and allograft rejection (Figure 7C). These pathways were upregulated relative to Ct samples, mirroring our previous findings of downregulation of the same processes after ocular IFNγ delivery (Figure 3). Collectively, these results show that in the setting of immune-driven corneal neuropathy, ocular neutralization of IFNγ prevents the development of functional and morphological changes in corneal nerves; this constitutes proof-of-concept of the neuropathogenic effect of this cytokine on the inflamed ocular surface.

**Fig. 7.**
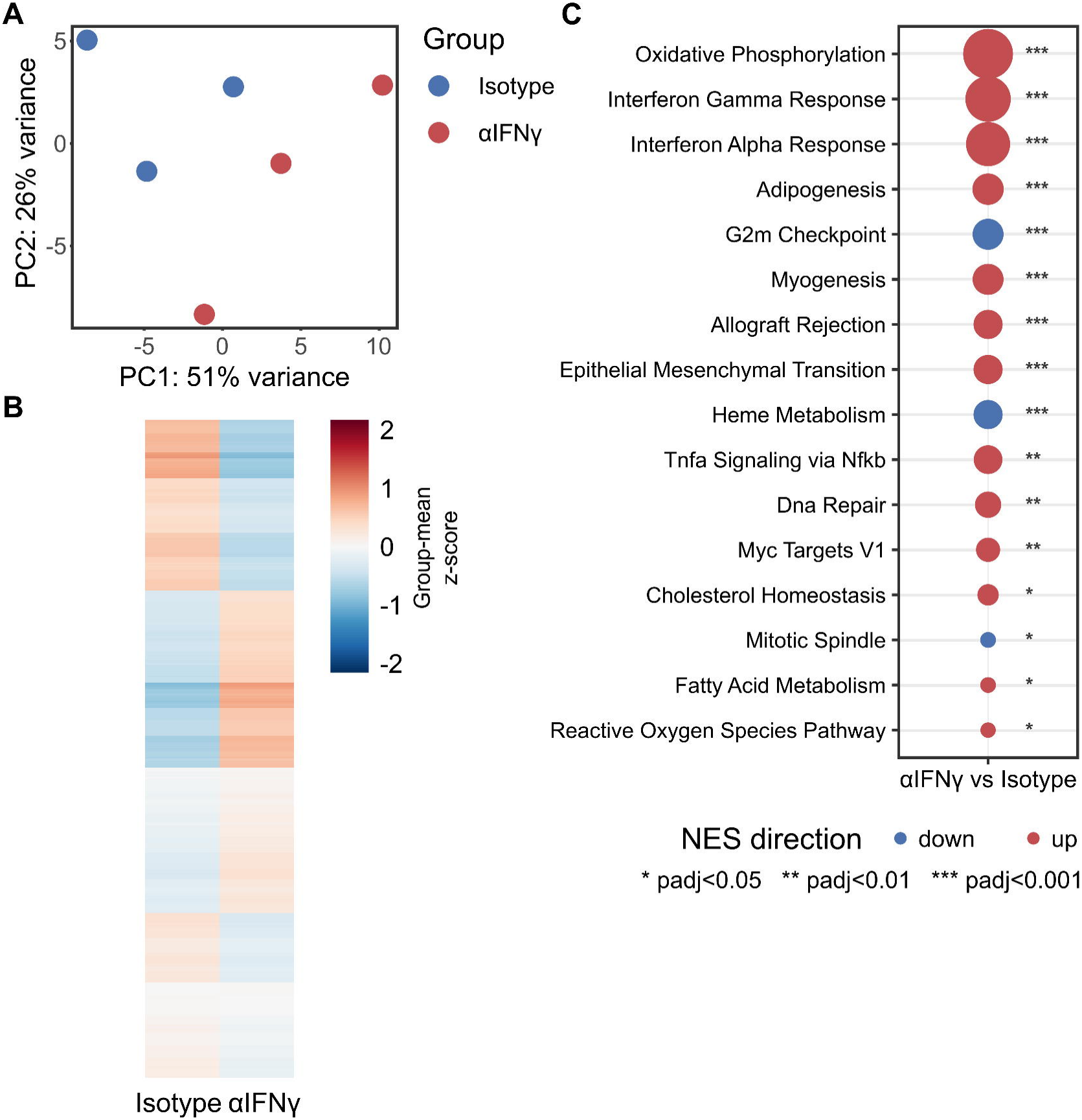
**Transcriptomic profile of the trigeminal ganglion of anti-IFNγ-treated mice.** Bulk RNA-seq of trigeminal ganglia from isotype- and anti-IFNγ-treated mice on day 30 of the Th1 ocular surface inflammation model (n=3 per group). **A)** Principal component analysis of the samples. **B)** Heatmap representing gene expression patterns in the two groups shown as group-mean z-scores (red, higher; blue, lower expression relative to the mean). **C)** Gene set enrichment analysis (Hallmark gene sets) of anti-IFNγ vs. isotype. Dot color indicates the direction of the normalized enrichment score (NES; blue, down; red, up) and dot size scales with −log_10_ adjusted p (capped at 20) . * adj. p<0.05, ** adj. p<0.01, *** adj. p<0.001.

### 5. Blockade of IFNγ signaling improves corneal nerve function in dry eye

Finally, we interrogated the effect of both IFNγ and IL-17 in a dry eye model, a more physiologically relevant disease context in which direct environmental stress and innate and adaptive immune activation contribute to ocular surface inflammation and thus may affect corneal nerves. We initially attempted to neutralize each cytokine with subconjunctival antibody injections, as done in Figure 5, in an extensively characterized dry eye model induced by surgical removal of the extraorbital lacrimal glands^23,42,45,55^. However, the repeated inflammatory effect of the injection itself (using either saline or isotype control antibody), compounded by ocular desiccation of the dry eye model, aggravated the corneal phenotype and confounded the baseline results. To circumvent this (Figure 8A), we resorted to topical blockade of intracellular IFNγ signaling or IL-17 activity with either pravastatin, which decreases CIITA activation (key event in IFNγ’s transcriptional program)^65,66^, or SR1001, which inhibits RORγt, the master transcription factor for IL-17 production and Th17 activity^67,68^. The efficacy of pravastatin in ameliorating corneal nerve dysfunction in a non-dry-eye model was shown in Figure 6. Here, mice treated with either inhibitor showed comparable corneal epithelial barrier disruption to PBS-treated dry eye mice (Figure 8B), in line with our previous finding that corneal epitheliopathy in this model is driven mostly by ocular desiccation rather than the adaptive immune response^23^. Analysis of corneal stromal macrophages (Figure 8D-E) showed that neither treatment modified the number of cells; however, IFNγ-signaling inhibition led to smaller cells and a trend toward amoeboid shapes, mirroring the effects of direct IFNγ delivery to the ocular surface (Figure 1) and pravastatin’s own effects in the non-dry-eye model (Figure 6). This confirmed that the dosing scheme was adequate to reach the corneal stroma.

**Fig. 8.**
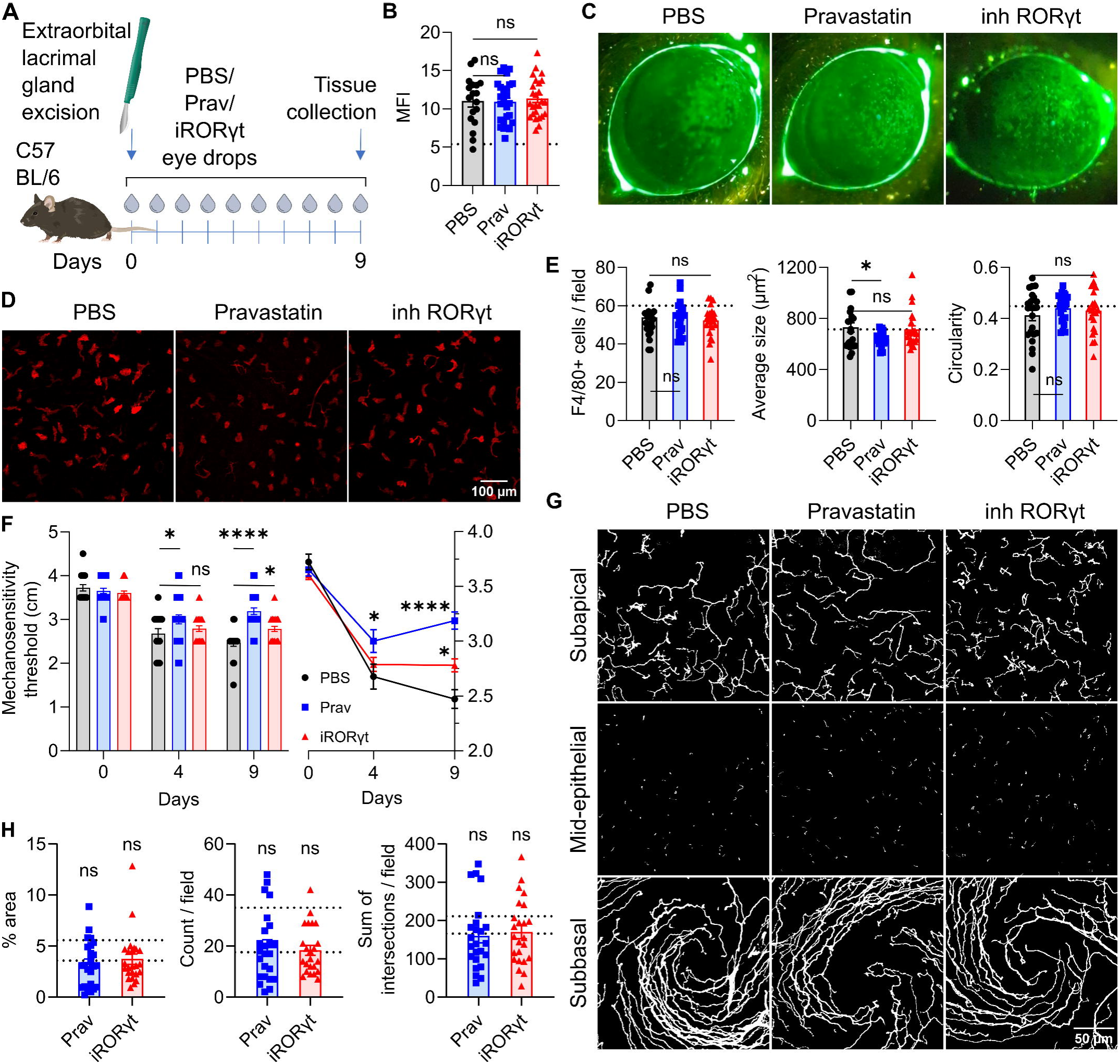
**Effect of IFNγ or IL-17 signaling inhibition on the ocular surface in a dry eye model. A)** Dry eye was induced by bilateral excision of the extraorbital lacrimal glands (day 0), and mice received PBS, pravastatin (IFNγ signaling inhibitor, Prav) or SR1001 (RORγt inhibitor -iRORγt, inh RORγt-) eye drops three times daily for 10 days. **B)** MFI and **C)** representative images of corneal dextran-fluorescein uptake. **D)** Representative micrographs of corneal macrophages (F4/80+, red) and **E)** number of cells per field, average size and circularity. **F)** Corneal mechanosensitivity on days 0, 4 and 9, shown as individual data points (left) and overall progression curves (right). **G)** Representative micrographs of anti-tubulin βIII-stained corneal wholemounts at the three epithelial levels, and **H)** subapical nerve-ending area, mid-epithelial nerve-ending count and subbasal intersections. Dotted lines indicate control mice in B and E and control (top line) and PBS (bottom line) mice in H. Bars show mean ± SEM; each point is one mouse/field, (n=6-8 mice/group, 2 experiments). One-way ANOVA with Dunnett’s test for B and E; linear mixed-effects model with Dunnett’s test for F and H (with mouse as a random effect). * p<0.05, **** p<0.0001; ns, not significant.

Having established a dry eye model to test IFNγ and IL-17 blockade, we measured corneal mechanosensitivity as an indicator of nerve function (Figure 8F). While saline-treated mice had worsening sensitivity over disease progression, IFNγ blockade led to significant improvement after 5 and 10 days of desiccation (overall effect 0.52, 95% CI 0.33–0.71; p < 0.001). Of note, IL-17 inhibition slowed the decrease in mechanosensitivity, with mice showing a statistically significant difference only after 10 days of treatment and of lesser magnitude than IFNγ blockade (overall effect 0.18, 95% CI −0.01 to 0.38; p = 0.06).

Capsaicin sensitivity did not differ between treatments, possibly because both IFNγ and IL-17 alone affected this readout in the direct delivery experiment and thus compensated each other in this experiment (not shown). Finally, corneal nerve morphology analysis showed fiber density loss at all intraepithelial levels analyzed, as previously described (Figure 8G-H). In line with the findings in the purely immune-driven model (Figure 6), neither pravastatin nor RORγt inhibitor treatment ameliorated corneal nerve loss after 10 days of ocular desiccation. Altogether, these findings show that IFNγ signaling also exerts a neuropathogenic effect during ocular desiccation, although it may not be the sole driver of corneal nerve damage in dry eye.

## Discussion

The pathophysiology of corneal neuropathy in the context of ocular surface inflammation is not fully understood. Although the pathogenic role of adaptive immunity, particularly of Th1 CD4+ T cells, in driving axonal damage has been previously established^21–23^, the effector mechanisms downstream of T cell activation remain unknown. Here we demonstrate that ocular surface signaling via IFNγ, a hallmark Th1 cytokine, is critical for the development of corneal axonopathy. We also suggest a potential site of action: direct signaling in corneal nerve endings, as IFNγ induces neurite retraction in cultured trigeminal sensory neurons and also a specific trigeminal transcriptomic response in vivo. Collectively, these results shed light on the mechanisms underlying corneal nerve changes during ocular inflammation and suggest new therapeutic targets.

Multiple lines of preclinical and clinical evidence have shown that CD4+ T cell-led adaptive immunity underlies inflammation-associated corneal neuropathy. Depletion of T cells prevents corneal nerve retraction in mice with herpetic keratitis^21,69^ and dry eye^23^, while enhancement of T cell activity by adoptive transfer or CD25 deficiency worsens corneal neuropathy^22,59^. In patients with infectious keratitis, reduced subbasal nerve density correlates with increased dendritic cells^70^, and following more recent interpretations of in vivo confocal microscopy, some of these cells may actually be T cells^71^. On the other hand, both IFNγ and IL-17 signaling are also recognized as critical to non-neural ocular surface tissue damage in ocular surface disorders. IFNγ promotes conjunctival epithelial metaplasia and goblet cell and corneal epithelial apoptosis/pyroptosis in dry eye mice^10,12,13,15^, and ocular IFNγ levels track goblet cell density and epithelial pathology in patients^16^. In line with this, ocular IFNγ delivery increased corneal epithelial turnover in our model (Figure 1D-E). Others have found a more severe corneal epithelial phenotype after ocular IFNγ delivery, which may be explained by the different dosing and mouse strain tested^51^. IL-17 favors corneal epithelial barrier disruption^72,73,11^, whereas IL-17-producing T cells underlie chronicity and exacerbations in dry eye mice^74,75^. Nonetheless, whether IFNγ or IL-17 signaling also contributes to corneal neuropathy has not been explored in detail.

We found that ocular IFNγ delivery recapitulates the corneal nerve phenotype observed in dry eye and ocular immune activation models: decreased mechanical sensitivity, increased capsaicin sensitivity, and nerve retraction (Figure 2). Cytokine injections were performed in the subconjunctival space, and due to the diffusion gradient, the central cornea was likely exposed to lower IFNγ concentrations than the peripheral cornea. Nonetheless, morphological changes were more marked in the center than in the periphery, which is consistent with dying-back axonopathy^76,77^: central fibers are the longest and retract first. This distal-first pattern may reflect either a direct stimulus at the terminal or impaired axonal maintenance from the neuron body, and our model cannot distinguish between these two possibilities. CNS and sympathetic neurons have been shown to retract their neurites in response to IFNγ signaling in their axons^78^, but whether trigeminal sensory neurons were sensitive to this cytokine was unknown. Supporting our hypothesis, trigeminal sensory neurons reacted to IFNγ in mixed trigeminal cultures (Figure 4). While consistent with direct action, non-neuronal mediation still cannot be excluded by this experiment. Furthermore, analyses of published datasets confirmed that these cells express the components of the IFNγ signaling pathway, and both IFN type 1 and 2 response genes are upregulated in the cornea-innervating neurons of mice with dry eye. However, we observed the opposite change (downregulation of the IFNγ signaling pathway) in the transcriptomic analysis of the whole trigeminal ganglion (including neurons and supporting cells) of IFNγ-treated mice (Figure 3), and consistently, the opposite change (upregulation) in mice in which ocular IFNγ signaling was neutralized (Figure 7). We interpret this as evidence of counterregulatory signaling within the trigeminal ganglion instigated by peripheral sensing of high IFNγ levels, which may serve as a protective, anticipatory response to viral infection^79^.

By contrast, ocular IL-17 delivery led to increased sensitivity to capsaicin, which activates TRPV1 channels on polymodal nociceptive fibers, but no changes in mechanical sensitivity, which is mostly determined by the activation of Piezo2 channels on mechanonociceptive fibers. Direct IL-17 signaling increases TRPV1 sensitivity of footpad-innervating neurons in mice, more so in females^34^. In this study, we did not observe sex differences in any of the models, which may be due to the biological divergence of trigeminal and dorsal root ganglion sensory neurons^37–40^. Ocular IL-17 delivery had no discernible negative effect on corneal nerve morphology in mice, in line with previous reports: this cytokine fosters nerve regeneration after corneal injury, likely by increasing local vascular endothelial growth factor A levels via neutrophil and platelet accumulation^27^. Consistently, addition of IL-17 did not induce neurite retraction in cultured trigeminal sensory neurons (Figure 4). This could be due to low expression of IL-17 receptors: reanalysis of a single-cell transcriptomic dataset^48^ showed that almost all cornea-innervating sensory neurons express IFNγ receptors while only a minor fraction expresses IL-17 receptors, mostly peptidergic neurons. A similar pattern was described in dorsal root ganglion sensory neurons, where co-expression of IL-17 receptor A and TRPV1 channels was confirmed by *in situ* hybridization^34^. This might explain the sensitization to capsaicin observed after ocular IL-17 delivery, but more work is warranted to confirm this hypothesis.

The key role of IFNγ in the development of immune-mediated corneal neuropathy was confirmed by both antibody-based neutralization and blockade of IFNγ signaling (Figures 5-8). On the one hand, the abnormal nerve function pattern (lower mechanosensitivity with capsaicin sensitization) observed upon ocular antigen challenge was consistent with that induced by direct ocular IFNγ delivery. On the other hand, reversal of morphological nerve changes by IFNγ neutralization was more marked in the corneal center than in the periphery, and the transcriptomic signature in the trigeminal ganglion was the opposite of that induced by ocular IFNγ delivery. Altogether, these findings underscore the predominant role of IFNγ in the pathogenesis of Th1 dominant, immune-mediated corneal nerve damage. By contrast, the same IFNγ signaling inhibition strategy ameliorated but did not completely prevent corneal nerve dysfunction in a dry eye model (Figure 8), a more complex disorder in which both IFNγ and IL-17 are pathogenic. IL-17 blockade had a smaller effect on the corneal nerve phenotype in this model, in line with the ocular cytokine delivery data (Figures 1-2). Since ocular desiccation, compounded by immune activation, underlies corneal epithelial damage in this model^23^, and neither IFNγ nor IL-17 blockade prevented corneal epithelial barrier disruption (Figure 8B-C), it is possible that corneal epitheliopathy contributed to nerve abnormalities. At any rate, the improvement in corneal hypoesthesia induced by IFNγ signaling inhibition evidenced the neuropathogenic role of this cytokine in dry eye. In line with this conclusion, some clinical studies have found higher IFNγ levels in the tears of subjects with more ocular discomfort^80^ or with mild dry eye signs but exaggerated symptoms^81^, and in post-LASIK patients with chronic dry eye^82^. Another report with a larger sample size observed that higher tear concentrations of IFNγ (and IL-10 and IL-17) segregated those dry eye patients with milder dry eye signs and symptoms from those with worse clinical findings (and higher IL-6 and IL-8 levels)^83^. This may seem to contradict our hypothesis; however, due to the marked heterogeneity of dry eye, it may also indicate those subjects with chronic, low-grade inflammation in which IFNγ signaling becomes a main driver of sensorineural abnormalities.

This study has limitations. First, while the neuropathogenic role of IFNγ in the ocular surface is established, its sources cannot be determined by our data. Our previous studies have shown that only the activation of Th1, but not Th2 or Th17, CD4+ T cells in the ocular surface leads to corneal nerve damage^22^, and conversely, CD4+ T cells are required for corneal neuropathy to develop in the same surgical dry eye model used in this report^23^. Th1 CD4+ T cells are not the only source of IFNγ in the ocular surface; CD8 T cells, NK cells, and type 1 innate lymphoid cells all secrete this cytokine, and the latter are responsible for the early local production of IFNγ in response to ocular desiccation^84,85^. However, we previously found that Th1 CD4+ T cells are required for sustained levels of IFNγ in tears in the same model^23^, which is in agreement with the contribution of these cells to chronic inflammation in dry eye6–8. Altogether, the evidence strongly supports a Th1 CD4+ T cell-IFNγ axis in the pathogenesis of inflammatory corneal neuropathy, although definitive confirmation would require IFNγ deletion in CD4+ T cells. Second, our data suggest that the cellular target of IFNγ signaling is likely the nerve endings themselves, but mediation by stromal macrophages or corneal epithelial cells cannot be ruled out. Indeed, macrophages reacted to IFNγ addition or blockade in parallel to corneal nerves in all models tested. The third element in our proposed Th1 CD4+ T cell-IFNγ-corneal nerve ending axis awaits confirmation by sensory neuron-specific deletion of IFNγ signaling. At any rate, our findings show that this cytokine is neuropathogenic in the ocular surface, and that IFNγ signaling represents a potential therapeutic target for inflammatory corneal neuropathy.

## Acknowledgments

Funding

This work was supported by research grants from Wellcome Trust (221859/Z/20/Z) and Agencia Nacional de Promoción Científica y Tecnológica (FONCyT PICT 2020-00138, PICT 2021-00109) awarded to JGG.

## Bibliography

1. Downie, L. E. et al. CLEAR - Anatomy and physiology of the anterior eye. Contact Lens Anterior Eye J. Br. Contact Lens Assoc. 44, 132–156 (2021).

2. Vereertbrugghen, A. & Galletti, J. G. Corneal nerves and their role in dry eye pathophysiology. Exp. Eye Res. 222, 109191 (2022).

3. Belmonte, C. et al. TFOS DEWS II pain and sensation report. Ocul. Surf. 15, 404– 437 (2017).

4. Stern, M. E., Schaumburg, C. S. & Pflugfelder, S. C. Dry eye as a mucosal autoimmune disease. Int. Rev. Immunol. 32, 19–41 (2013).

5. Galletti, J. G., Guzmán, M. & Giordano, M. N. Mucosal immune tolerance at the ocular surface in health and disease. Immunology 150, 397–407 (2017).

6. Niederkorn, J. Y. et al. Desiccating stress induces T cell-mediated Sjögren’s Syndrome-like lacrimal keratoconjunctivitis. J. Immunol. Baltim. Md 1950 176, 3950– 3957 (2006).

7. Chauhan, S. K. et al. Autoimmunity in dry eye is due to resistance of Th17 to Treg suppression. J. Immunol. Baltim. Md 1950 182, 1247–1252 (2009).

8. Chen, Y. et al. IFN-γ-Expressing Th17 Cells Are Required for Development of Severe Ocular Surface Autoimmunity. J. Immunol. Baltim. Md 1950 199, 1163–1169 (2017).

9. Pflugfelder, S. C., Corrales, R. M. & de Paiva, C. S. T helper cytokines in dry eye disease. Exp. Eye Res. 117, 118–125 (2013).

10. De Paiva, C. S., et al. Dry eye-induced conjunctival epithelial squamous metaplasia is modulated by interferon-gamma. Invest. Ophthalmol. Vis. Sci. 48, 2553–2560 (2007).

11. Paiva, de. IL-17 disrupts corneal barrier following desiccating stress. Mucosal Immunol 10.1038/mi.2009.5 (2009) doi: 10.1038/mi.2009.5.

12. Zhang, X. et al. Desiccating stress induces CD4+ T-cell-mediated Sjögren’s syndrome-like corneal epithelial apoptosis via activation of the extrinsic apoptotic pathway by interferon-γ. Am. J. Pathol. 179, 1807–1814 (2011).

13. Yang, X., et al. IFN-γ Facilitates Corneal Epithelial Cell Pyroptosis Through the JAK2/STAT1 Pathway in Dry Eye. Invest. Ophthalmol. Vis. Sci. 64, 34 (2023).

14. Zhang, X., et al. Interferon-γ Exacerbates Dry Eye–Induced Apoptosis in Conjunctiva through Dual Apoptotic Pathways. Invest. Ophthalmol. Vis. Sci. 52, 6279–6285 (2011).

15. Zhang, X. et al. Topical interferon-gamma neutralization prevents conjunctival goblet cell loss in experimental murine dry eye. Exp. Eye Res. 118, 117–124 (2014).

16. Pflugfelder, S. C., et al. Aqueous Tear Deficiency Increases Conjunctival Interferon-γ (IFN-γ) Expression and Goblet Cell Loss. Invest. Ophthalmol. Vis. Sci. 56, 7545–7550 (2015).

17. Coursey, T. G., Tukler Henriksson, J., Barbosa, F. L., de Paiva, C. S. & Pflugfelder, S. C. Interferon-γ-Induced Unfolded Protein Response in Conjunctival Goblet Cells as a Cause of Mucin Deficiency in Sjögren Syndrome. Am. J. Pathol. 186, 1547–1558 (2016).

18. Yu, J., et al. Topical Administration of 0.3% Tofacitinib Suppresses M1 Macrophage Polarization and Allograft Corneal Rejection by Blocking STAT1 Activation in the Rat Cornea. Transl. Vis. Sci. Technol. 11, 34 (2022).

19. Yu, J. et al. Upadacitinib inhibits corneal inflammation and neovascularization by suppressing M1 macrophage infiltration in the corneal alkali burn model. Int. Immunopharmacol. 116, 109680 (2023).

20. Liu, G., Wu, H., Lu, P. & Zhang, X. Interleukin (IL)-17A Promotes Angiogenesis in an Experimental Corneal Neovascularization Model. Curr. Eye Res. 42, 368–379 (2017).

21. Royer, D. J. et al. Complement and CD4+ T cells drive context-specific corneal sensory neuropathy. eLife 8, e48378 (2019).

22. Vereertbrugghen, A. et al. An ocular Th1 immune response promotes corneal nerve damage independently of the development of corneal epitheliopathy. J. Neuroinflammation 20, 120 (2023).

23. Vereertbrugghen, A. et al. CD4+ T cells drive corneal nerve damage but not epitheliopathy in an acute aqueous-deficient dry eye model. Proc. Natl. Acad. Sci. U. S. A. 121, e2407648121 (2024).

24. Ahn, J., Lee, J. & Kim, S. Interferon-gamma inhibits the neuronal differentiation of neural progenitor cells by inhibiting the expression of Neurogenin2 via the JAK/STAT1 pathway. Biochem. Biophys. Res. Commun. 466, 52–59 (2015).

25. Warre-Cornish, K. et al. Interferon-γ signaling in human iPSC-derived neurons recapitulates neurodevelopmental disorder phenotypes. Sci. Adv. 6, eaay9506 (2020).

26. Chisholm, S. P., Cervi, A. L., Nagpal, S. & Lomax, A. E. Interleukin-17A increases neurite outgrowth from adult postganglionic sympathetic neurons. J. Neurosci. Off. J. Soc. Neurosci. 32, 1146–1155 (2012).

27. Li, Z., Burns, A. R., Han, L., Rumbaut, R. E. & Smith, C. W. IL-17 and VEGF Are Necessary for Efficient Corneal Nerve Regeneration. Am. J. Pathol. 178, 1106–1116 (2011).

28. Neumann, H., Schmidt, H., Wilharm, E., Behrens, L. & Wekerle, H. Interferon gamma gene expression in sensory neurons: evidence for autocrine gene regulation. J. Exp. Med. 186, 2023–2031 (1997).

29. Vikman, K., Robertson, B., Grant, G., Liljeborg, A. & Kristensson, K. Interferon-gamma receptors are expressed at synapses in the rat superficial dorsal horn and lateral spinal nucleus. J. Neurocytol. 27, 749–759 (1998).

30. Richter, F. et al. Interleukin-17 sensitizes joint nociceptors to mechanical stimuli and contributes to arthritic pain through neuronal interleukin-17 receptors in rodents. Arthritis Rheum. 64, 4125–4134 (2012).

31. Segond von Banchet, G., et al. Neuronal IL-17 receptor upregulates TRPV4 but not TRPV1 receptors in DRG neurons and mediates mechanical but not thermal hyperalgesia. Mol. Cell. Neurosci. 52, 152–160 (2013).

32. Natura, G. et al. Antinociceptive interactions between excitatory interferon-γ and interleukin-17 in sensory neurons. Brain. Behav. Immun. 124, 55–73 (2025).

33. Wang, X. et al. Driving axon regeneration by orchestrating neuronal and non-neuronal innate immune responses via the IFNγ-cGAS-STING axis. Neuron 111, 236–255.e7 (2023).

34. Luo, X. et al. IL-23/IL-17A/TRPV1 Axis Produces Mechanical Pain via Macrophage-Sensory Neuron Crosstalk in Female Mice. Neuron 109, 2691–2706.e5 (2021).

35. Lin, Y., et al. CD4+CD25− T-Cell–Secreted IFN-γ Promotes Corneal Nerve Degeneration in Diabetic Mice. Invest. Ophthalmol. Vis. Sci. 66, 15 (2025).

36. Müller. Corneal nerves: structure, contents and function. Exp. Eye Res. 10.1016/S0014-4835(03)00050-2 (2003) doi: 10.1016/S0014-4835(03)00050-2.

37. Lopes, D. M., Denk, F. & McMahon, S. B. The Molecular Fingerprint of Dorsal Root and Trigeminal Ganglion Neurons. Front. Mol. Neurosci. 10, 304 (2017).

38. Megat, S. et al. Differences between Dorsal Root and Trigeminal Ganglion Nociceptors in Mice Revealed by Translational Profiling. J. Neurosci. Off. J. Soc. Neurosci. 39, 6829–6847 (2019).

39. Su, S., Kim, M., Liedtke, W. & Chen, Y. Neurobiology of the trigeminal ganglion in comparison to the dorsal root ganglion. Pain 167, 1992–2006 (2026).

40. Goyal, S., Zurek, N. A. & Alles, S. R. A. Comparative Electrophysiological Analysis of Trigeminal and Dorsal Root Ganglion Neurons in Mice. eNeuro 13, ENEURO.0269-26.2026 (2026).

41. Guzmán, M., et al. Restoring conjunctival tolerance by topical nuclear factor-κB inhibitors reduces preservative-facilitated allergic conjunctivitis in mice. Invest. Ophthalmol. Vis. Sci. 55, 6116–6126 (2014).

42. Guzmán, M. et al. Mucosal tolerance disruption favors disease progression in an extraorbital lacrimal gland excision model of murine dry eye. Exp. Eye Res. 151, 19–22 (2016).

43. Guzmán, M. et al. Desiccating stress-induced disruption of ocular surface immune tolerance drives dry eye disease. Clin. Exp. Immunol. 184, 248–256 (2016).

44. Yamazaki. The Semaphorin 3A inhibitor SM-345431 preserves corneal nerve and epithelial integrity in a murine dry eye model. Sci Rep 10.1038/s41598-017-15682-1 (2017) doi: 10.1038/s41598-017-15682-1.

45. Pizzano, M. et al. Transient Receptor Potential Vanilloid-1 Channels Facilitate Axonal Degeneration of Corneal Sensory Nerves in Dry Eye. Am. J. Pathol. 194, 810–827 (2024).

46. Tadvalkar, G., Pal-Ghosh, S., Pajoohesh-Ganji, A. & Stepp, M. A. The impact of euthanasia and enucleation on mouse corneal epithelial axon density and nerve terminal morphology. Ocul. Surf. 18, 821–828 (2020).

47. Katzenell, S., Cabrera, J. R., North, B. J. & Leib, D. A. Isolation, Purification, and Culture of Primary Murine Sensory Neurons. Methods Mol. Biol. 1656, 229–251 (2017).

48. Yun, H. et al. The production of the chemokine CCL2 by corneal sensory neurons initiates anti-viral immunity at the cornea and trigeminal ganglion. Cell Rep. 45, 116693 (2026).

49. Zhang, J. et al. Involvement of endoplasmic reticulum stress in trigeminal ganglion corneal neuron injury in dry eye disease. Front. Mol. Neurosci. 16, 1083850 (2023).

50. Me, R., Gao, N., Dai, C. & Yu, F.-S. X. IL-17 Promotes Pseudomonas aeruginosa Keratitis in C57BL/6 Mouse Corneas. J. Immunol. 204, 169–179 (2020).

51. Ko, J. H., Kim, S., Ryu, J. S., Song, H. J. & Oh, J. Y. Interferon-γ elicits the ocular surface pathology mimicking dry eye through direct modulation of resident corneal cells. Cell Death Discov. 9, 209 (2023).

52. Giroux, M., Schmidt, M. & Descoteaux, A. IFN-gamma-induced MHC class II expression: transactivation of class II transactivator promoter IV by IFN regulatory factor-1 is regulated by protein kinase C-alpha. J. Immunol. 171, 4187–4194 (2003).

53. St Leger, A. J., et al. An Ocular Commensal Protects against Corneal Infection by Driving an Interleukin-17 Response from Mucosal γδ T Cells. Immunity 47, 148–158.e5 (2017).

54. Eio, E. et al. Evaluation of Corneal Sensitivity: Tools We Have. Diagnostics 15, 1785 (2025).

55. Pizzano, M. et al. A transient receptor potential vanilloid 1-dependent corneal- trigeminal neuroinflammatory circuit promotes corneal neuropathy. Exp. Mol. Med. 58, 605–621 (2026).

56. Felipe, C. D., Gonzalez, G. G., Gallar, J. & Belmonte, C. Quantification and immunocytochemical characteristics of trigeminal ganglion neurons projecting to the cornea: effect of corneal wounding. Eur. J. Pain 3, 31–39 (1999).

57. Subramanian, A. et al. Gene set enrichment analysis: a knowledge-based approach for interpreting genome-wide expression profiles. Proc. Natl. Acad. Sci. U. S. A. 102, 15545–15550 (2005).

58. Khatri, P., Sirota, M. & Butte, A. J. Ten years of pathway analysis: current approaches and outstanding challenges. PLoS Comput. Biol. 8, e1002375 (2012).

59. Stepp, M. A. et al. Reduced intraepithelial corneal nerve density and sensitivity accompany desiccating stress and aging in C57BL/6 mice. Exp. Eye Res. 169, 91–98 (2018).

60. Stepp, M. A., et al. Reduced Corneal Innervation in the CD25 Null Model of Sjögren Syndrome. Int. J. Mol. Sci. 19, 3821 (2018).

61. Sullivan, C. et al. Evidence for a phenotypic switch in corneal afferents after lacrimal gland excision. Exp. Eye Res. 218, 109005 (2022).

62. Yaman, E. et al. Modulation of corneal sensory processing and pain responses by dry eye and corneal wounding. Front. Cell. Neurosci. 20, 1767673 (2026).

63. Wen, C. et al. Interferon signaling pathways in health and disease. Mol. Biomed. 6, 135 (2025).

64. Amatya, N., Garg, A. V. & Gaffen, S. L. IL-17 Signaling: The Yin and the Yang. Trends Immunol. 38, 310–322 (2017).

65. Lee, S. J., Qin, H. & Benveniste, E. N. The IFN-gamma-induced transcriptional program of the CIITA gene is inhibited by statins. Eur. J. Immunol. 38, 2325–2336 (2008).

66. Kwak, B., Mulhaupt, F., Myit, S. & Mach, F. Statins as a newly recognized type of immunomodulator. Nat. Med. 6, 1399–1402 (2000).

67. Solt, L. A. et al. Suppression of TH17 differentiation and autoimmunity by a synthetic ROR ligand. Nature 472, 491–494 (2011).

68. Huh, J. R. & Littman, D. R. Small molecule inhibitors of RORγt: Targeting Th17 cells and other applications. Eur. J. Immunol. 42, 2232–2237 (2012).

69. Yun. Reversible nerve damage and corneal pathology in murine herpes simplex stromal keratitis. J. Virol. 10.1128/JVI.01146-14 (2014) doi: 10.1128/JVI.01146-14.

70. Cruzat, A., et al. Inflammation and the Nervous System: The Connection in the Cornea in Patients with Infectious Keratitis. Invest. Ophthalmol. Vis. Sci. 52, 5136–5143 (2011).

71. Downie, L. E. et al. Redefining the human corneal immune compartment using dynamic intravital imaging. Proc. Natl. Acad. Sci. U. S. A. 120, e2217795120 (2023).

72. Li, L., et al. Conjunctiva Resident γδ T Cells Expressed High Level of IL-17A and Promoted the Severity of Dry Eye. Invest. Ophthalmol. Vis. Sci. 63, 13 (2022).

73. Alam, J. et al. IL-17 Producing Lymphocytes Cause Dry Eye and Corneal Disease With Aging in RXRα Mutant Mouse. Front. Med. 9, 849990 (2022).

74. Chen, Y., Chauhan, S. K., Lee, H. S., Saban, D. R. & Dana, R. Chronic dry eye disease is principally mediated by effector memory Th17 cells. Mucosal Immunol. 7, 38– 45 (2014).

75. Foulsham, W. et al. Aged Mice Exhibit Severe Exacerbations of Dry Eye Disease with an Amplified Memory Th17 Cell Response. Am. J. Pathol. 190, 1474–1482 (2020).

76. Cavanagh, J. B. The ‘dying back’ process. A common denominator in many naturally occurring and toxic neuropathies. Arch. Pathol. Lab. Med. 103, 659–664 (1979).

77. Coleman, M. Axon degeneration mechanisms: commonality amid diversity. Nat. Rev. Neurosci. 6, 889–898 (2005).

78. Kim, I.-J., Beck, H. N., Lein, P. J. & Higgins, D. Interferon gamma induces retrograde dendritic retraction and inhibits synapse formation. J. Neurosci. Off. J. Soc. Neurosci. 22, 4530–4539 (2002).

79. Clark, D. N., Begg, L. R. & Filiano, A. J. Unique aspects of IFN-γ/STAT1 signaling in neurons. Immunol. Rev. 311, 187–204 (2022).

80. Tong, L., Wong, T. Y. & Cheng, Y. Level of tear cytokines in population-level participants and correlation with clinical features. Cytokine 110, 452–458 (2018).

81. Shetty, R., et al. Lower Vitamin D Level and Distinct Tear Cytokine Profile Were Observed in Patients with Mild Dry Eye Signs but Exaggerated Symptoms. Transl. Vis. Sci. Technol. 5, 16 (2016).

82. Zhao, L. et al. Clinical Characteristics and Tear Film Biomarkers in Patients With Chronic Dry Eye Disease After Femtosecond Laser-Assisted Laser in Situ Keratomileusis. J. Refract. Surg. 39, 556–563 (2023).

83. Chen, Y., Mallem, K., Asbell, P. A. & Ying, G.-S. A latent profile analysis of tear cytokines and their association with severity of dry eye disease in the Dry Eye Assessment and Management (DREAM) study. Sci. Rep. 14, 526 (2024).

84. Chen, Y. et al. Interferon-γ-secreting NK cells promote induction of dry eye disease. J. Leukoc. Biol. 89, 965–972 (2011).

85. Coursey, T. G., Bohat, R., Barbosa, F. L., Pflugfelder, S. C. & de Paiva, C. S. Desiccating stress-induced chemokine expression in the epithelium is dependent on upregulation of NKG2D/RAE-1 and release of IFN-γ in experimental dry eye. J. Immunol. Baltim. Md 1950 193, 5264–5272 (2014).

